# A fertility inhibition protein targets the pilus-tip protein VirB5 to restrict the spread of competing plasmids

**DOI:** 10.64898/2026.12.18.775178

**Authors:** Yannick Baffert, Yasmine Makhloufi, Loïc Codemo, Quentin Rouger, Charles Coluzzi, Marie-Eve Val, Eric Cascales, Kévin Macé, Christian Lesterlin, Sarah Bigot

## Abstract

Conjugative plasmids are genetic elements that drive the horizontal dissemination of antibiotic resistance genes. One of the strategies they use to ensure their spread within bacterial populations relies on a fertility inhibition (FI) mechanism that outcompetes co-resident plasmids by restricting their transfer. Although numerous FI systems have been identified, the molecular mechanisms underlying their activity remain poorly understood. Here, we characterize the mechanism of fertility inhibition mediated by Tir, an FI factor initially identified in the R100 plasmid and whose gene is disrupted in the carbapenemase-encoding pOXA-48 plasmid, a loss proposed to account for its dissemination success. Our data indicate that *tir* interruption does not enhance pOXA-48 transfer, arguing against a role for Tir as an autoinhibitor of its host plasmid. Instead, we show that the intact pOXA-48 Tir acts *in trans*, through a mechanism that depends on VirB5, the pilus-tip protein characteristic of one class of conjugative machineries (MPF_T_). The conjugative system of pOXA-48 belongs to a different class and lacks a canonical VirB5, consistent with the insensitivity of this plasmid to its own Tir protein. By linking a plasmid-encoded FI factor to a distinctive component of the MPF_T_ conjugation machinery, our findings reveal how conjugative plasmids can exploit the diversification of Type IV secretion system architectures to restrict the dissemination of co-resident plasmids. Comparative genomic analyses reveal that Tir homologues are widely distributed among conjugative plasmids belonging to diverse incompatibility groups, indicating that Tir-mediated interference represents a broadly conserved strategy for plasmid competition.

**Significance:** By limiting the dissemination of co-resident plasmids, FI systems provide a means for plasmids to compete for access to bacterial hosts and favor their own propagation within bacterial communities. Among the fertility inhibition systems characterized to date, the underlying mechanisms generally fall into two major categories. Most act either by repressing expression of genes encoding the conjugative transfer machinery or by directly inhibiting the activity of the Type 4 Coupling Protein, thereby preventing substrate transfer through an assembled secretion system. Our findings identify a distinct fertility inhibition strategy that relies on inhibition of a structural component of the Type IV secretion system. Together, our study uncovers a previously unrecognized mechanism of fertility inhibition and highlights the sophisticated competitive strategies evolved by conjugative plasmids to favor their own dissemination and persistence within bacterial populations.

## Introduction

The worldwide dissemination of multidrug-resistant bacteria is largely driven by the horizontal transfer of conjugative plasmids carrying resistance genes against most classes of clinically relevant antibiotics. In natural and clinical environments, bacterial cells can harbor multiple conjugative plasmids that compete for dissemination within bacterial populations. This competition has driven the evolution of fertility inhibition (FI) systems, plasmid-encoded factors that inhibit the transfer of co-resident conjugative plasmids. Numerous FI factors have been identified that target different stages of the conjugation process (1). Among the FI mechanisms characterized to date, several directly inhibit the activity of the type IV coupling protein T4CP (2–6), which couples the DNA substrate to the type IV secretion system (T4SS) for transport into the recipient cell (7, 8). Others repress the expression of transfer genes (9– 12). Additional FI systems prevent the formation of functional conjugative pili, although the mechanisms underlying their inhibitory activity remain uncharacterized (13, 14). Despite being discovered several decades ago, most FI systems have been described only at the genetic level, and the molecular basis of their activity remains poorly understood.

Tir is one such FI factor with an unknown mode of action. Encoded by the IncFII R100 plasmid, Tir was identified in 1985 as an inhibitor of RP4 plasmid transfer (15). Interest in Tir was recently renewed following observations made on the clinically important carbapenem-resistance plasmid pOXA-48. In this plasmid lineage, *tir* is disrupted by insertion of the transposon Tn*1999*, and loss of Tir activity has been proposed to contribute to the successful dissemination of pOXA-48 (16, 17). This observation raised the hypothesis that Tir may inhibit the transfer of the plasmid that encodes it, contrasting with the classical role of FI factors, which act *in trans* to restrict the transfer of co-resident plasmids and thereby favor their own dissemination. We therefore revisited the role of Tir by restoring the interrupted *tir* gene of pOXA-48 to elucidate its mechanism of action and to determine whether Tir can act as an autoinhibitor.

We show that Tir does not inhibit pOXA-48 transfer *in cis*, arguing against an autoinhibitory role in plasmid transfer. Instead, we identify that Tir selectively inhibits plasmids of MPF_T_ conjugative systems, which include plasmid RP4, by targeting VirB5. Conjugative T4SSs are large and diverse protein complexes that are classified according to their membrane-associated mating pair formation (MPF) systems, which assemble the transport channel and conjugative extracellular pili required for conjugation. Among the major MPF classes found in Gram-negative bacteria are MPF_T_, MPF_F_, and MPF_I_ (18, 19). These systems differ in both composition and architecture, reflecting distinct evolutionary lineages. MPF_T_ systems are characterized by the presence of VirB5, a conserved protein located at the distal tip of the conjugative pilus and required for efficient transfer (20–22). Pilus-tip proteins of other MPF families, including structural homologues of VirB5 recently identified (23), are highly divergent from those of MPF_T_ systems. This divergence may explain why these conjugative systems escape Tir-mediated inhibition and why Tir specificity is restricted to MPF_T_ plasmids.

## Results

### Tir does not inhibit the transfer of its encoding plasmid

We first directly addressed the superspreader hypothesis proposed for pOXA-48 (17). In this clinically important carbapenem-resistance plasmid, *tir* is disrupted by insertion of the transposon Tn*1999* (16), and this disruption has been proposed to promote the dissemination of pOXA-48 in clinical settings. According to this model, Tir would inhibit transfer of its host plasmid, such that disruption of *tir* would relieve this self-inhibition and enhance plasmid spread. To test this hypothesis, we reconstructed a wild-type *tir* allele by excising Tn*1999* (Figure 1a) and compared the conjugation frequency of the resulting plasmid (*tir*) with that of the native pOXA-48 plasmid carrying the interrupted allele (Ω*tir*). Restoration of *tir* had no detectable effect on plasmid transfer, as both plasmids exhibited indistinguishable conjugation frequencies (Figure 1b). To verify that the restored allele encoded a functional Tir protein, we introduced RP4, the plasmid originally used to identify Tir from R100 (15), into strains carrying either the Ω*tir* plasmid or the *tir*-restored derivative and quantified transfer of both co-resident plasmids (Figure 1c). As previously reported for Tir from the R100 plasmid, which shares 86% sequence identity with pOXA-48 Tir, the *tir*-restored plasmid strongly inhibited RP4 transfer, reducing conjugation frequencies by approximately three orders of magnitude, whereas the Ω*tir* plasmid had no effect. Thus, Tir encoded by pOXA-48 is fully functional when restored but does not impair transfer of its host plasmid. Together, these results show that, under the conditions tested, Tir does not mediate self-inhibition of its encoding plasmid but acts *in trans* to restrict the transfer of susceptible co-resident plasmids.

**Figure 1.**
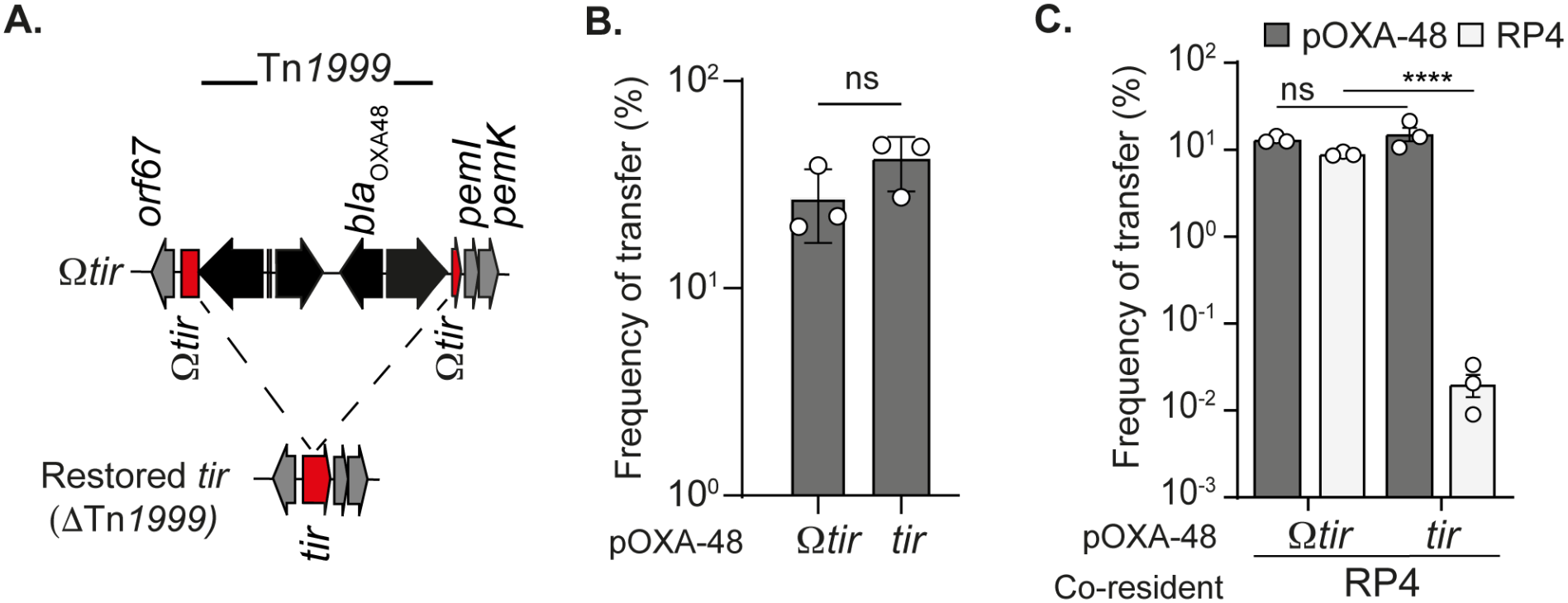
Restoration of a functional Tir protein by deletion of Tn*1999* does not affect pOXA-48 self-transfer. **(A)** Schematic representation of the pOXA-48 region containing the carbapenem resistance transposon Tn*1999* (black) inserted within the *tir* gene (red). *tir* is shown either interrupted by Tn*1999* (Ω*tir*) or restored following deletion of the transposon (ΔTn*1999*). **(B)** Conjugative transfer frequencies of pOXA-48 carrying either the interrupted (Ω*tir*) or restored (*tir*, ΔTn*1999*) allele. Bars represent the mean ± SD of three independent experiments (white circles). Statistical significance was determined using an unpaired two-tailed t test. ns, not significant. **(C)** Conjugative transfer frequencies of pOXA-48 (dark gray) and the co-resident plasmid RP4 (light grey) in strains carrying either the interrupted (Ω*tir*) or restored (*tir*, ΔTn*1999*) pOXA-48 allele. Bars represent the mean ± SD of three independent experiments (white circles). Statistical significance was determined using an unpaired two-tailed t test. ns, not significant; ****, *P* < 0.0001.

### Tir is a fertility inhibition protein targeting MPF_T_ plasmids

To investigate the function of Tir, we used the reconstructed *tir* gene of pOXA-48 and assessed its effect on the transfer of diverse conjugative plasmids belonging to diverse incompatibility groups classified according to their MPF type. Tir was ectopically produced from the pTrc99a vector in donor cells carrying the tested plasmid, and transfer efficiency was quantified. Fold inhibition was calculated as the ratio of conjugation frequencies measured with the empty vector versus Tir production. Tir produced from pTrc99a inhibited RP4 transfer (Figure 2a), consistent with the activity of the *tir*-restored pOXA-48 plasmid (Figure 1c). We further found that Tir selectively inhibited the transfer of MPF_T_ plasmids, with the notable exceptions of R6K and RIP113 plasmids, whose transfer was unaffected. In contrast, Tir had no detectable effect on MPF_I_ or MPF_F_ plasmids (Figure 2a). To determine whether Tir acts exclusively on the transfer process in donor cells or can also interfere with plasmid acquisition in recipient cells, we produced Tir in the recipient and assessed its inhibitory activity. Tir production in recipient cells had no effect on the conjugation frequencies of the MPF_T_ RP4 and R388 plasmids (Figure 2b). These results indicate that Tir acts from the donor and does not interfere with plasmid entry or subsequent establishment in the recipient, ruling out an exclusion-like mechanism. Together, these results demonstrate that Tir specifically inhibits the transfer of most MPF_T_ plasmids in donor cells.

**Figure 2.**
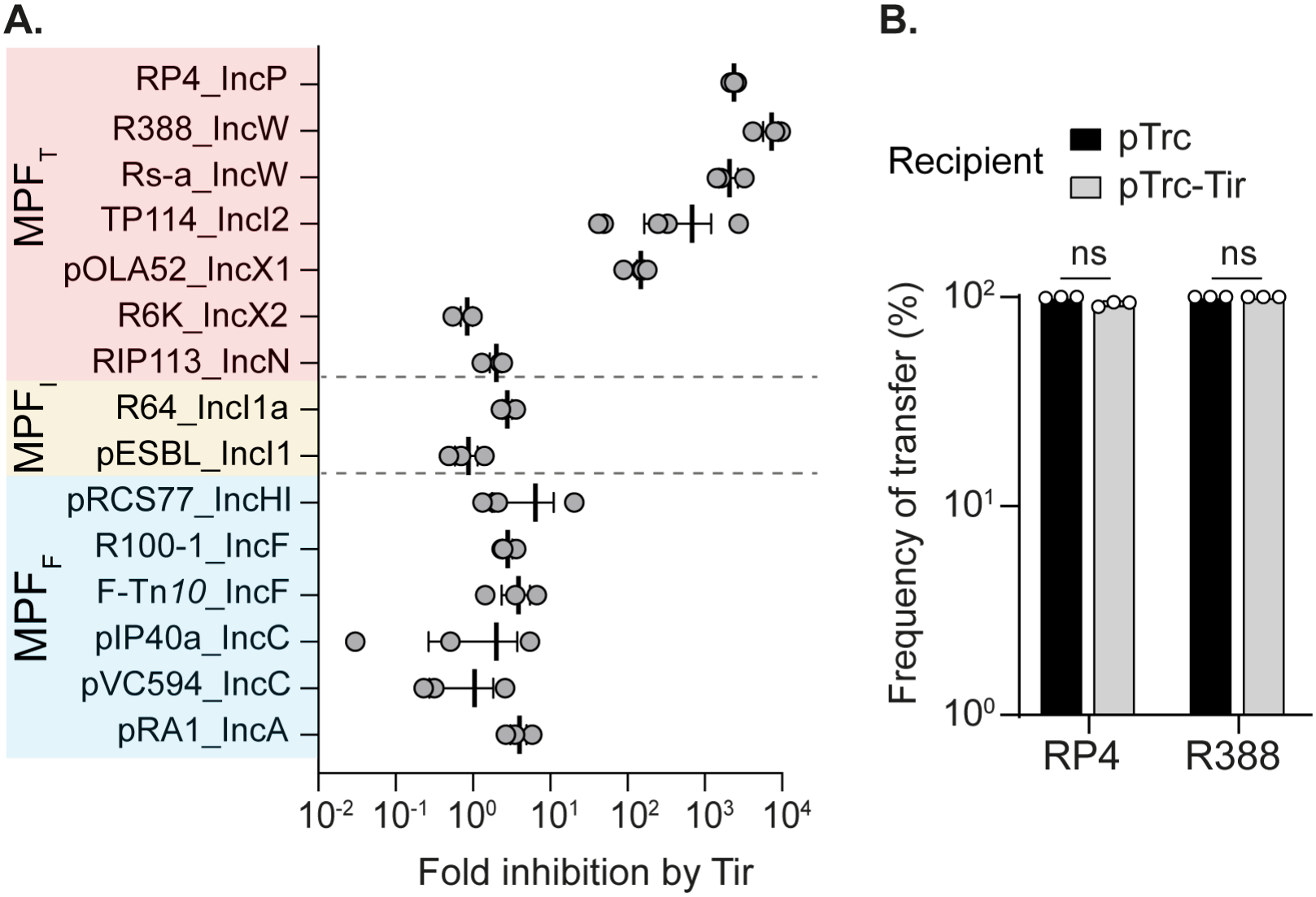
Tir inhibits the transfer of MPF_T_ plasmids only when produced in donor cells. **(A)** Fold inhibition of conjugative transfer upon Tir production in donor cells for a panel of conjugative plasmids. Fold inhibition was calculated as the ratio of the transfer frequency in the absence of Tir to that in the presence of Tir. Plasmid incompatibility (Inc) groups are indicated, and the mating pair formation (MPF) systems are color-coded as follows: MPF_F_ (blue), MPF_I_ (yellow), and MPF_T_ (pink). Data represent the mean ± SD of at least three independent experiments (gray circles). **(B)** Conjugative transfer frequencies of RP4 and R388 when Tir was produced in recipient cells (pTrc-Tir) or in the control strain carrying the empty vector (pTrc). Bars represent the mean ± SD of three independent experiments (white circles). Statistical significance was assessed using an unpaired two-tailed t test; ns, not significant.

### The predicted catalytic site of the CPBP-type membrane protein Tir is required for fertility inhibition

Tir is a 217-amino-acid protein containing a conserved domain of the CPBP (CAAX protease and bacteriocin-processing enzyme) family (24) (Figure 3a) and is predicted to contain seven transmembrane helices (Figure 3b). To determine its subcellular localization, we fused the fluorescent protein YPet at the N-terminus of Tir. This fusion retained inhibitory activity toward RP4 and R388 transfer (Figure S1a). Fluorescence microscopy showed that Tir localizes predominantly at the cell periphery, consistent with a membrane localization as predicted from its transmembrane domains (Figure 3c). The functional N-terminal fusion may indicate a cytoplasmic N-terminus, as GFP variants fold and fluoresce properly when attached to cytoplasmic domains of inner-membrane proteins (25) whereas GFP exported to the periplasm generally fails to fluoresce (26). CPBP family members include eukaryotic CAAX-processing enzymes such as Rce1 (27), as well as bacterial membrane proteins including MroQ (28), SpdC (29) and Abx1 (30), which have been proposed to function as intramembrane endopeptidases. Sequence alignment of CPBP domains identified conserved residues in Tir, including E136, H170 and H206 (Figure 3a), predicted to form a catalytic site. Structural modelling using AlphaFold3 supported the spatial proximity of these residues forming a potential catalytic pocket (Figure 3d). To test the functional importance of this putative catalytic site, we generated Tir variants in which the conserved residues E135A/E136A and H170A were substituted by alanine. To ensure complete inactivation, we substituted both E135 and E136, as the corresponding glutamate residues are required for catalysis in Rce1 (27, 31). In contrast to wild-type Tir, which reduced RP4 and R388 conjugation frequencies by approximately 2-3 orders of magnitude when expressed in donor cells, both mutant variants failed to inhibit plasmid transfer (Figure 3e). Analysis of these variants as N-terminal YPet fusions showed that they were correctly localized to the membrane, similarly to wild-type Tir (Figure S1b), excluding defects in expression or localization. These results demonstrate that conserved residues defining the predicted CPBP catalytic site are essential for Tir-mediated fertility inhibition, consistent with a model in which Tir functions as an intramembrane protease.

**Figure 3.**
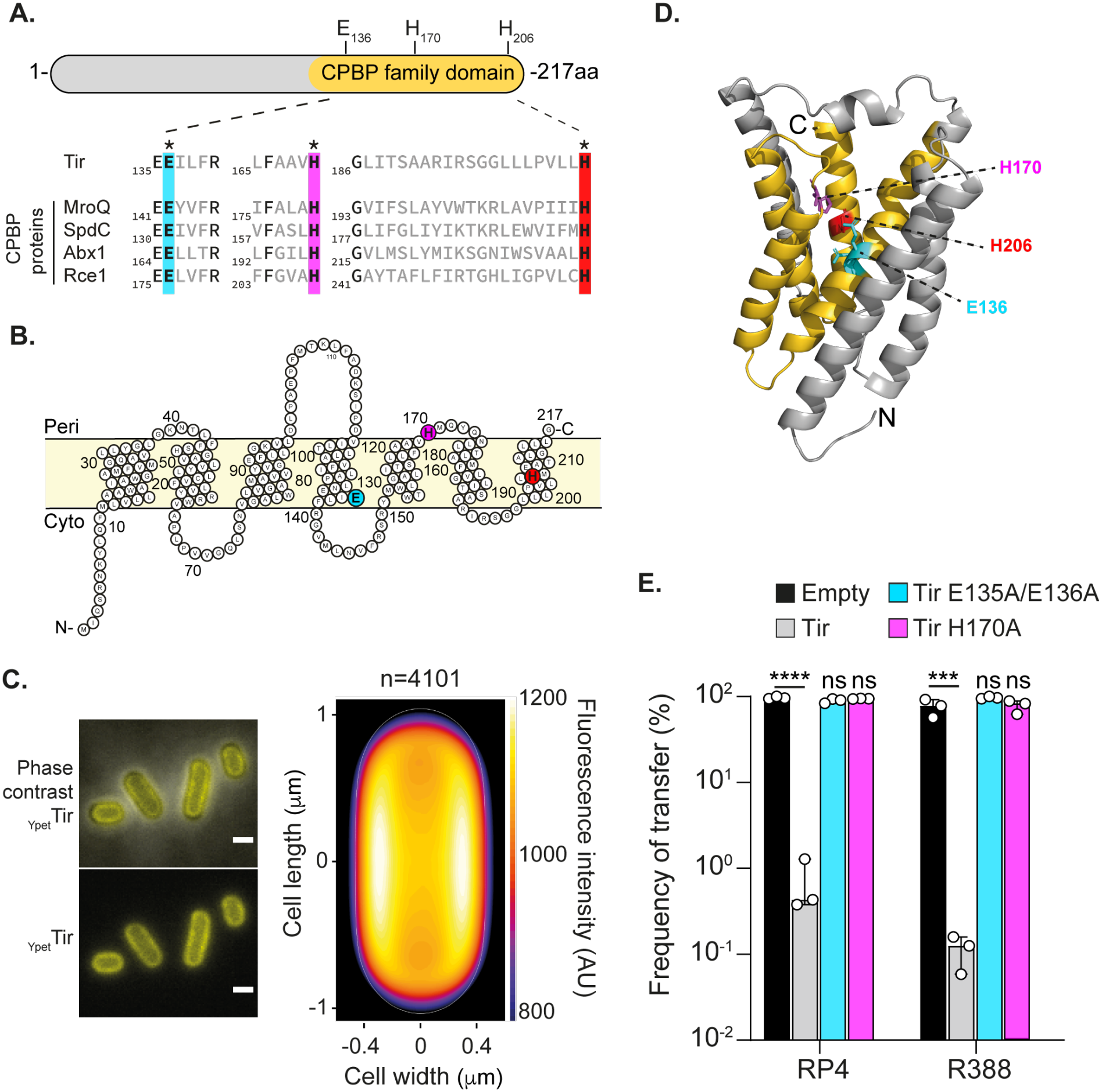
Tir is an inner membrane protein containing a conserved CPBP catalytic domain required for fertility inhibition. **(A)** Schematic representation of Tir showing the conserved CPBP domain. Conserved catalytic residues E136, H170, and H206 are highlighted in blue, magenta, and red, respectively, and their conservation is illustrated by amino acid sequence alignment. **(B)** Predicted membrane topology of Tir generated with Protter (https://protter.ethz.ch). Conserved catalytic residues are color-coded as in A. Peri: periplasm; Cyto: cytoplasm. **(C)** Left, representative fluorescence microscopy image of cells producing the functional YPet-Tir fusion from the pTrc plasmid. Right, two-dimensional localization heat map generated by aligning and normalizing fluorescence signals from n=4,101 cells collected from three independent biological replicates. The fluorescence intensity scale is shown on the right. Scale bars, 1 μm. **(D)** AlphaFold3-predicted structure of Tir. The CPBP domain is shown in yellow, and the conserved catalytic residues are indicated by dashed lines. **(E)** Conjugative transfer frequencies of RP4 and R388 in donor cells carrying the empty vector, wild-type Tir, or the catalytic mutants E135A/E136A (double substitution of the conserved glutamate) and H170A. Bars represent the mean ± SD of three independent experiments (white circles). Statistical significance was determined by one-way ANOVA followed by Tukey’s multiple-comparison test. ns, not significant; ***, *P* = 0.0002; ****, *P* < 0.0001.

### The type IV coupling protein is not the target of Tir

Several FI systems inhibit conjugation by targeting the T4CP (2–6), an inner-membrane anchored component of the conjugative T4SS. Given that Tir is also membrane localized, we tested whether it inhibits conjugation through a similar target. To address this, we analyzed the mobilization of two plasmids with distinct requirements for coupling proteins (Figure 4a). Mobilization of ColE1 depends on both the T4CP and the T4SS provided by a conjugative helper plasmid, whereas CloDF13 relies only on the helper-encoded T4SS for transfer because it encodes its own T4CP. This setup allows distinguishing between Tir targeting the helper T4CP or the T4SS. We found that mobilization of both ColE1 and CloDF13 by the RP4 conjugative machinery is inhibited in the presence of Tir (Figure 4b). If Tir targeted the helper-encoded T4CP, mobilization of ColE1 should have been inhibited, whereas CloDF13 transfer, which mobilizes independently of the helper T4CP through its own coupling protein, should have remained unaffected. These results argue against the T4CP of RP4 being the primary target of Tir. We next considered whether Tir might interfere with T4CP of CloDF13 or mobilized plasmid-specific relaxosome components which could indirectly account for the inhibition observed. To test this possibility, we examined their mobilization using the F plasmid, whose transfer system is not sensitive to Tir. Under these conditions, mobilization of both ColE1 and CloDF13 was unaffected by Tir production (Figure 4b). This observation excludes a direct effect of Tir on relaxosome components and further supports the conclusion that Tir does not inhibit conjugation by targeting the T4CP of CloDF13 or RP4 plasmids.

**Figure 4.**
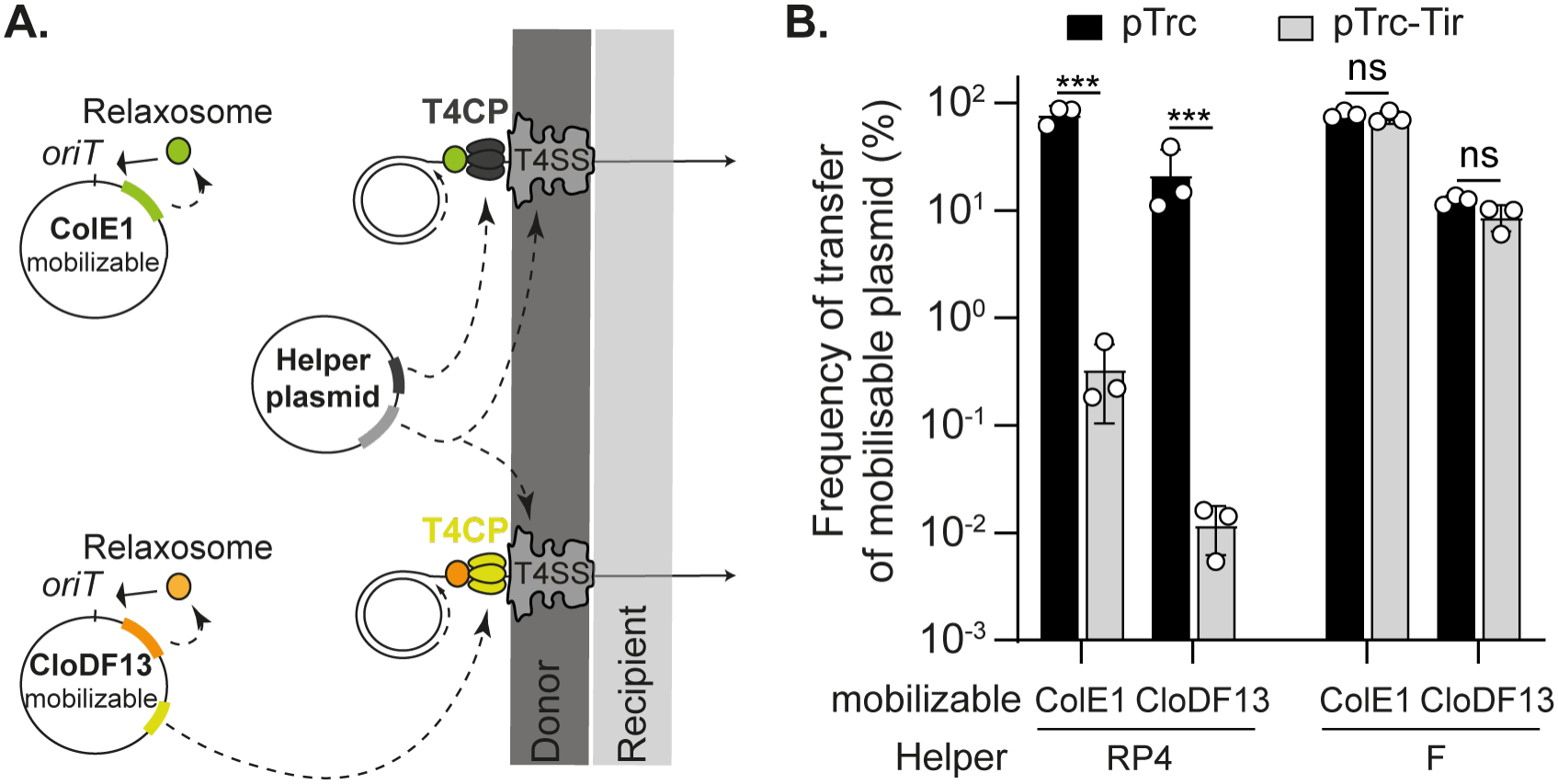
Tir does not inhibit conjugation by targeting the type IV coupling protein. **(A)** Schematic representation of ColE1 and CloDF13 mobilization by a helper conjugative plasmid. ColE1 relies on both the type IV coupling protein (T4CP) and the type IV secretion system (T4SS) encoded by the helper plasmid, whereas CloDF13 encodes its own T4CP and is mobilized through the helper plasmid T4SS. **(B)** Mobilization frequencies of ColE1 and CloDF13 in the presence of the indicated helper plasmids carrying either the empty vector (pTrc) or Tir (pTrc-Tir). Bars represent the mean ± SD of three independent experiments (white circles). Statistical significance was determined using an unpaired two-tailed t test. ns, not significant; ***, *P* = 0.0008 and P = 0.0006.

### Tir blocks infection by the plasmid-dependent PRD1 bacteriophage

Plasmid-dependent phages (PDPs) exploit the conjugative pilus as a receptor to infect and lyse bacterial cells (32). We therefore asked whether Tir-mediated inhibition of conjugation could also affect infection by PDPs. To address this, we examined susceptibility to bacteriophage PRD1, which specifically infects bacteria producing the conjugative pilus encoded by MPF_T_ plasmids such as RP4 and R388 (33). Phage infectivity was measured using plaque assays on soft agar bacterial lawns and quantified using an infectivity index (see Methods). As expected, PRD1 efficiently infected and lysed cells carrying either RP4 or R388, producing clear plaques (Figure 5a). In contrast, Tir production completely abolished plaque formation, indicating that Tir prevents PRD1 infection. This effect depended on Tir catalytic activity, as the H170A mutant failed to reduce infectivity and behaved similarly to the empty vector control. Thus, Tir blocks PRD1 infection through a catalytic mechanism.

**Figure 5.**
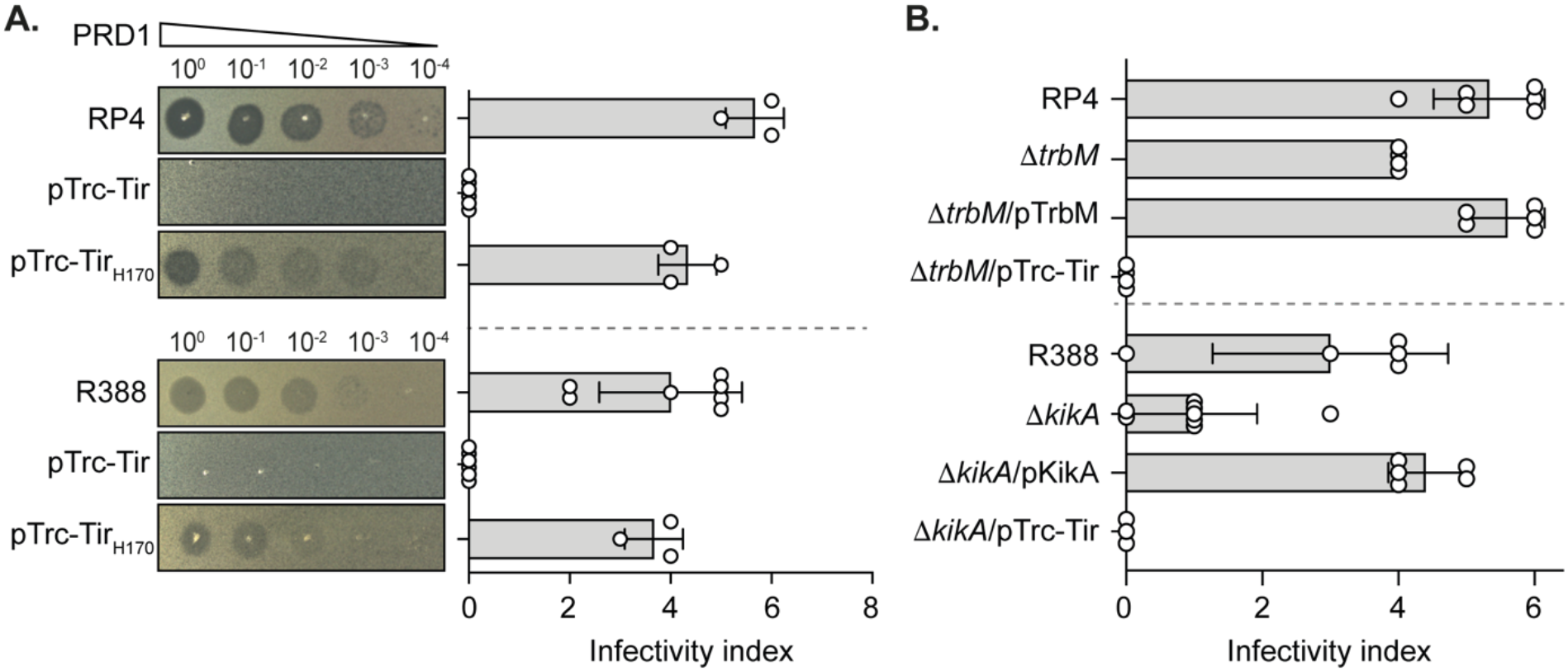
Tir prevents infection by the PRD1 plasmid-dependent bacteriophage. **(A)** Representative PRD1 plaque assays on bacterial lawns (left) and quantification of phage infectivity expressed as the infectivity index (right). Cells carried either RP4 or R388 alone, or together with the Tir expression vector (pTrc-Tir), or a vector producing the catalytically inactive variant (pTrc-Tir H170A). Serial ten-fold dilutions of the phage lysate, from 10^0^ to 10^−4^, were spotted on each lawn. Bars represent the mean ± SD of at least three independent experiments (white circles). **(B)** PRD1 infectivity index of strains carrying wild-type RP4 or R388, the corresponding *trbM*/*kikA* deletion mutants, or complemented derivatives, in the absence or presence of Tir (pTrc-Tir). Bars represent the mean ± SD of at least three independent experiments (white circles).

In addition to recognizing conjugative pili, PRD1 has been reported to interact with Pep, the pKM101 plasmid-encoded cell surface adhesin to promote efficient infection (34, 35). We therefore considered the possibility that the loss of PRD1 infectivity caused by Tir might result either from inhibition of pilus biogenesis or from interference with this adhesin. R388 and RP4 encode respectively KikA and TrbM adhesins, two Pep-like homologues (36, 37). Deletion of *kikA* from R388 or *trbM* from RP4 reduced, but did not abolish, PRD1 infectivity, confirming that these adhesins facilitate infection without being strictly required for phage entry (Figure 5b). We next tested whether Tir remained active in the absence of these proteins. Tir completely blocked PRD1 infection in both RP4 Δ*trbM* and R388 Δ*kikA* strains (Figure 5b), indicating that its inhibitory activity does not depend on TrbM or KikA and does not result from direct targeting of these adhesins. Instead, these results support a model in which Tir prevents formation of a functional phage receptor.

### Tir acts through the T4SS component VirB5

Our results favor the hypothesis that Tir inhibits conjugation at the level of the T4SS. To identify Tir’s molecular target, we used an AlphaFold-based framework (23) to screen for interactions between Tir and individual components of the MPF_T_ T4SSs encoded by plasmids sensitive (R388, RP4) and resistant (R6K, RIP113) to Tir (Figure 2a). Screening consistently identified the pilus tip protein VirB5 as the top predicted interactant in both sensitive and resistant plasmids (Table S1). Sequence comparison of VirB5 homologues revealed a conserved GXXV motif immediately downstream of the signal peptide (SP) cleavage site (Figure 6a). Within this motif, VirB5 proteins from Tir-sensitive plasmids such as RP4, R388, TP114 and pOLA52 carry a GIPV sequence, whereas those from Tir-resistant plasmids such as RIP113 and R6K display the alternative variants GIIV and GVIV, respectively (Figure 6a). This correlation suggested that residues within this motif may determine susceptibility to Tir. To determine whether residues within the GXXV motif govern Tir susceptibility, we first examined the role of the central residues in VirB5 from Tir-sensitive plasmids RP4 and R388, both carrying a GIPV motif. We generated a series of VirB5 variants carrying substitutions corresponding to naturally occurring residues found in Tir-resistant plasmids (Figure 6a). Mutant *virB5* alleles were expressed *in trans* from a plasmid and first assessed for their ability to complement the transfer defect of R388Δ*trwJ*_*B5*_ and RP4Δ*trbJ*_*B5*_ derivatives. After confirming that all variants efficiently complemented the transfer defect of the corresponding *virB5* deletion mutants in absence of Tir (Figure S2a and S2b), we assessed their susceptibility to Tir by measuring fold inhibition. Changing the isoleucine residue to valine, thereby generating a GVPV motif, had no detectable effect on Tir-mediated inhibition (Figure 6b). In contrast, substitution of the proline residue by isoleucine fully abolished Tir sensitivity in both RP4 and R388, regardless of the identity of the preceding residue (GIIV and GVIV motifs) (Figure 6b). These results identify the third residue of the GXXV motif as the major determinant of Tir susceptibility. Whereas proline is associated with sensitivity, isoleucine is consistently associated with resistance.

**Figure 6.**
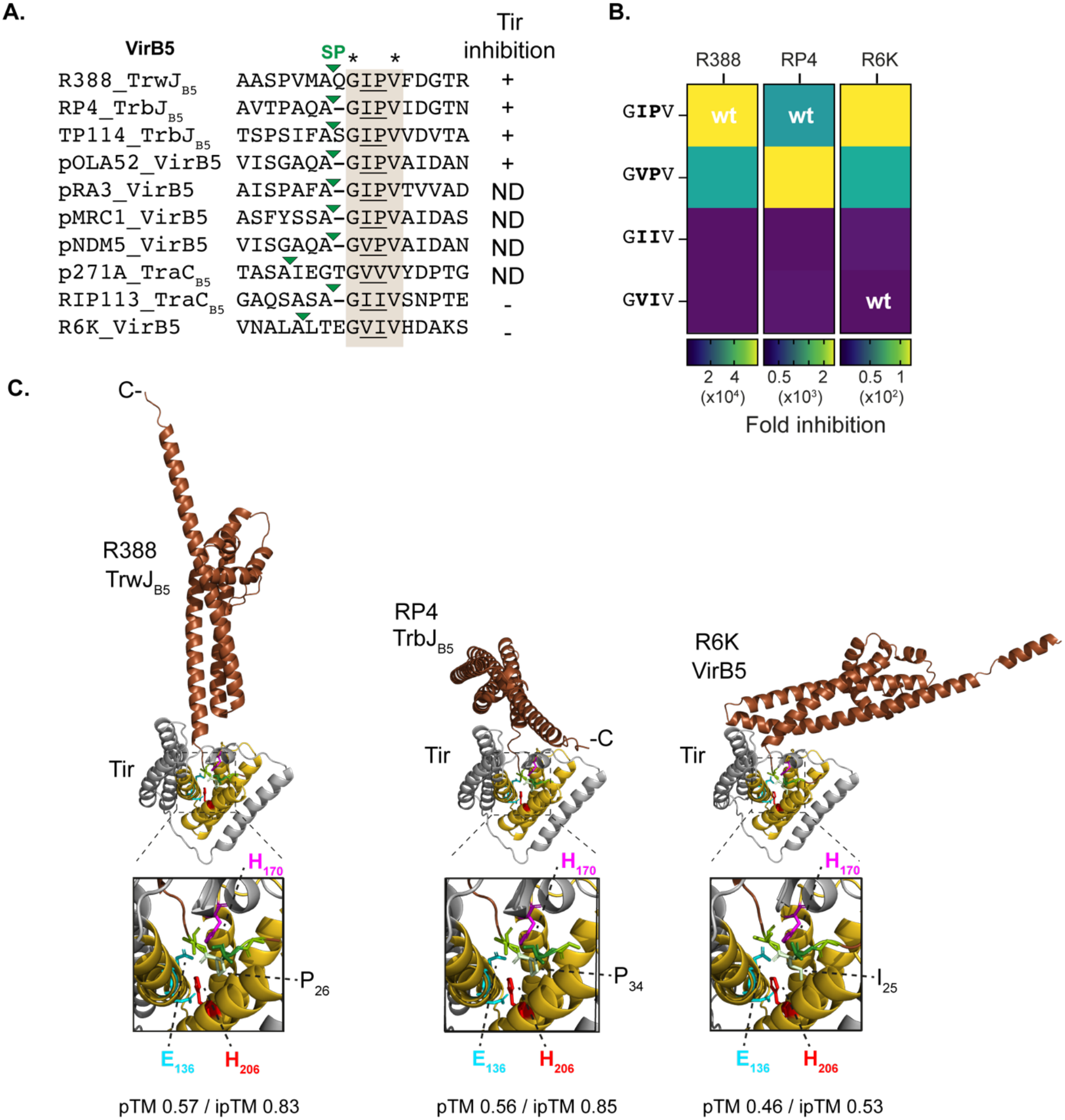
Fertility inhibition by Tir depends on the sequence of a conserved N-terminal motif of the MPF_T_ pilus-tip protein VirB5. **(A)** Alignment of the N-terminal regions of VirB5 proteins from representative MPF_T_ plasmids. For consistency, these proteins are collectively referred to as VirB5 throughout the manuscript, although they are annotated as TrwJ_B5_ in R388, TrbJ_B5_ in RP4 and TP114, TraC_B5_ in p271A and RIP113, and VirB5 in the remaining plasmids. The predicted signal peptide (SP) cleavage site is indicated by a green triangle. The conserved N-terminal motif immediately downstream of the cleavage site is highlighted by a brown box. Asterisks indicate conserved residues, whereas variable residues are underlined. The susceptibility of each corresponding plasmid to Tir-mediated fertility inhibition is indicated as positive (+), negative (−), or not determined (ND). **(B)** Heat map showing the fold inhibition of conjugative transfer mediated by Tir for RP4, R388, and R6K *virB5* deletion mutants complemented with VirB5 variants carrying the indicated N-terminal motifs (bold letters denote amino acid substitutions). For each plasmid, the native VirB5 motif is indicated as WT. Fold inhibition was calculated as the ratio of the transfer frequency in the absence of Tir to that in the presence of Tir. The color scale is shown below, the more yellow the color, the stronger the inhibition. **(C)** AlphaFold3 models predicting the interaction between Tir and the pilus-tip proteins TrwJ_B5_ of R388, TrbJ_B5_ of RP4, and VirB5 of R6K. For simplicity, all proteins are hereafter referred to as VirB5. **Top row**, overall view of the predicted complex showing VirB5 (brown) interacting with Tir (silver). The CPBP domain of Tir is highlighted in gold. **Middle row**, enlarged view of the Tir catalytic pocket. Catalytic residues E136, H170, and H206 are shown in blue, magenta, and red, respectively, whereas the conserved N-terminal motif of VirB5 is shown in green. The proline residue (P26 in R388 VirB5 and P34 in RP4 VirB5) or the isoleucine residue (I25 in R6K VirB5) positioned opposite the Tir catalytic pocket are indicated in black.

We next asked whether introducing Tir-associated residues into a naturally resistant VirB5 protein could restore sensitivity to Tir. To address this question, we used the VirB5 protein from the IncX2 plasmid R6K, which carries a GVIV motif and whose transfer is unaffected by Tir (Figure 2a and Figure 6a). All tested variants complemented the transfer defect of the *virB5* deletion mutant in absence of Tir (Figure S2c). In presence of Tir, variants carrying isoleucine at both variable positions remained fully resistant to Tir (Figure 6b). In contrast, introduction of a proline residue at the third position was sufficient to restore Tir-mediated inhibition, regardless of whether the preceding residue was valine or isoleucine. Together, these gain- and loss-of-function mutants confirm the third residue of the GXXV motif as the primary determinant of Tir susceptibility. Proline promotes sensitivity, whereas isoleucine confers resistance, with the adjacent residue contributing little to the phenotype.

### The free N-terminal GIPV motif of VirB5 is critical for Tir susceptibility and VirB5 activity

VirB5 is synthesized as a precursor carrying a Sec-dependent signal peptide, and the conserved GXPV sequence lies immediately downstream of the SP cleavage site, at the extreme N terminus of the mature protein (Figure 6a). Insertion of an 11-amino-acid VSV-G tag immediately downstream of the TrwJ_B5_ signal peptide, which displaces the GIPV motif by 11 residues from the N-terminus of the mature protein, abolished Tir-mediated inhibition (Figure S3). In contrast, a C-terminal Strep-tag had no effect on Tir susceptibility. These results indicate that the N-terminal region of mature VirB5 is important for Tir activity. This requirement may reflect accessibility of the motif, which could decrease as it is displaced from the N terminus. Consistent with this, R6K VirB5 carries three additional residues (LTE) upstream of its motif (Figure 6a), and Tir inhibition of R6K was weaker than that of R388 or RP4, when the GVIV motif was changed to GIPV (Figure 6b and Figure S2c).

AlphaFold3 modelling of Tir in complex with mature VirB5 from R388, RP4 and R6K, lacking their Sec-dependent signal peptides, predicted that the conserved N-terminal motif engages the Tir catalytic pocket in all three models (Figure 6c). The predicted confidence was high in the interaction region, with higher ipTM scores for VirB5 from R388 and RP4 than from R6K. To predict where Tir would cleave the N-terminus of mature TrwJ_B5_, we compared our AlphaFold3 Tir-TrwJ_B5_ model with the crystal structure of MmRce1 (PDB 4CAD), a well-characterized intramembrane protease of the same CPBP/Rce1 family whose active site and catalytic mechanism are known. Structural alignment of Tir onto MmRce1 shows that both the conserved transmembrane core (1.16 Å RMSD across 47 pruned Cα pairs) and the catalytic site (0.70 Å RMSD across the six conserved active-site residues) are closely conserved (Figure S4a). In this superposition, the Pro4-Val5 peptide bond of TrwJ_B5_ sits directly in the catalytic center, with Pro4 hydrogen-bonded to the conserved catalytic histidine His206 (2.47 ± 0.03 Å across all five models) and positioned directly opposite the catalytic water molecule of MmRce1 (HOH2004) that drives peptide-bond cleavage (Figure S4b). Because this arrangement places the predicted cleavage right after Pro4 (G2-I3-P4 ↓ V5) and points to the GIP tripeptide as a candidate recognition and cleavage motif, we constructed *trwJ*_*B5*_ΔGIP and *trbJ*_B5_ΔGIP deletion mutants to test whether removing these residues abolishes Tir targeting (Figure S5). Complementation with the ΔGIP-VirB5 variant resulted in strongly reduced conjugation frequencies for both RP4 and R388 compared with complementation with wild-type VirB5 and also failed to support PRD1 infection (Figure S5). Altogether, these results show that alteration of the N-terminal GIPV motif is sufficient to compromise VirB5 function and support a model in which Tir acts by modifying the N-terminal region of mature VirB5.

### Tir homologues are detected in specific MPF plasmids

To investigate the distribution of Tir among bacterial plasmids, we searched the PLSDB database for Tir homologues (see methods). This analysis identified 1,752 *tir*-encoded plasmids among a curated dataset of 9,267 conjugative plasmids assigned to an incompatibility group. Tir homologues were found predominantly in MPF_I_ and MPF_F_ plasmids, with a prevalence in the IncL/M/F incompatibility groups (Figure 7a). Indeed, *tir* was present in 100% of IncL plasmids, 99.4% of IncM plasmids, and 31.1% of IncF plasmids. Analysis of *tir* integrity across plasmid groups further revealed that most IncL plasmids carry an interrupted *tir* allele (Figure 7b). This pattern is largely explained by the predominance within this group of pOXA-48 and its derivatives, in which *tir* is disrupted by insertion of Tn*1999* (16). Despite being present on distant plasmids, phylogenetic analysis of complete Tir homologues showed that Tir proteins are highly conserved, collapsing into only nine clusters at 98% identity and 90% coverage (Figure S6). Two lineages were identified. Tir from IncL/M plasmids forms a divergent branch, whereas Tir proteins from other incompatibility groups cluster mainly with those of IncF plasmids. As expected, the restored pOXA-48 Tir grouped within the IncL/M plasmids lineage with strong bootstrap support values.

**Figure 7.**
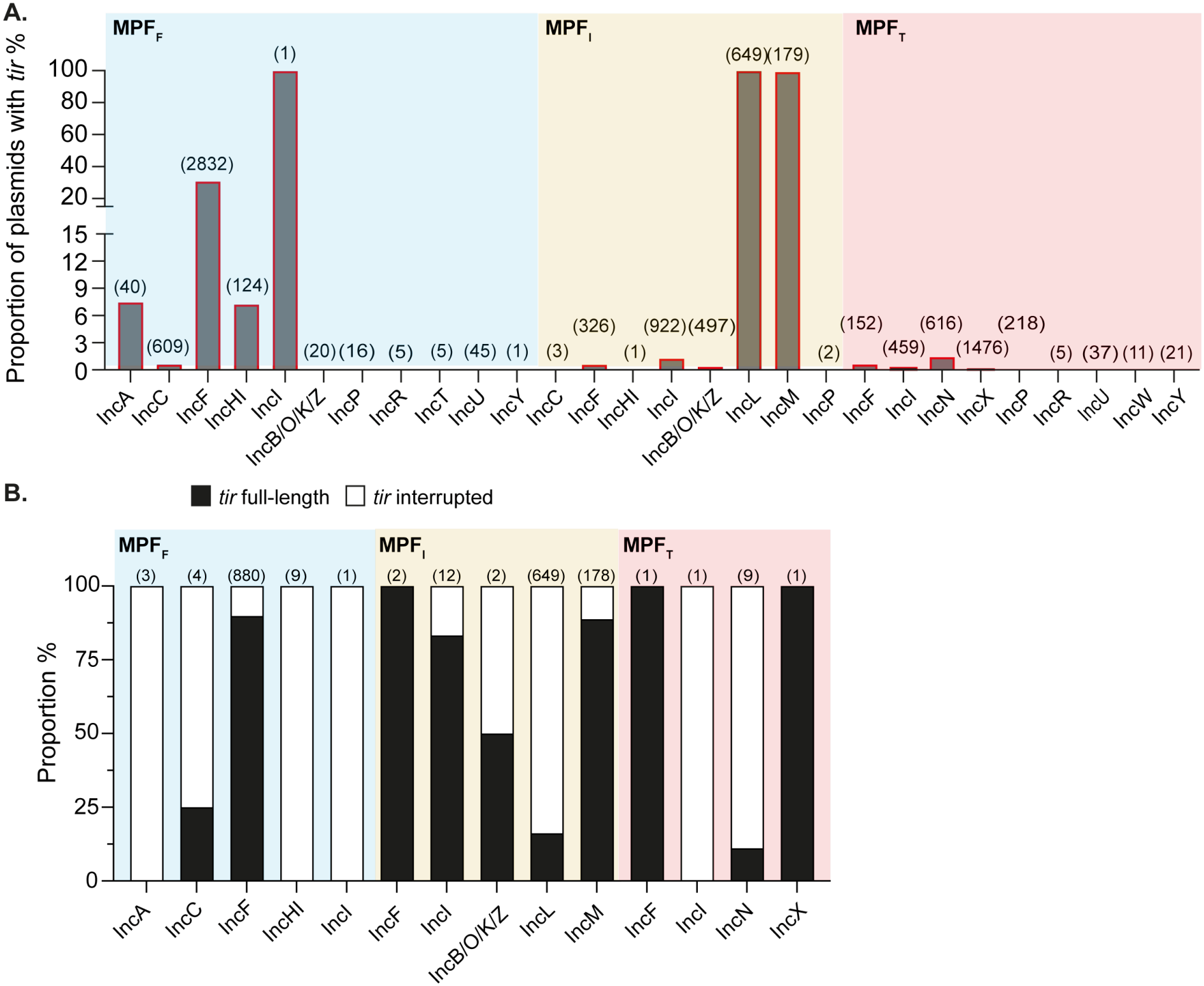
Distribution and conservation of *tir* among conjugative plasmids. **(A)** Proportion of conjugative plasmids from the PLSDB database encoding a *tir* homologue. **(B)** Distribution of full-length and interrupted *tir* genes among *tir*-positive plasmids within each incompatibility group. Black bars represent the proportion of plasmids carrying an intact, full-length *tir* gene, whereas white bars represent the proportion carrying an interrupted *tir* gene. Plasmid incompatibility (Inc) groups are indicated, and mating pair formation (MPF) systems are color-coded as follows: MPF_F_ (blue), MPF_I_ (yellow), and MPF_T_ (pink). The number of plasmids is indicated in parentheses above each histogram.

Surprisingly, Tir homologues were detected in twelve MPF_T_ plasmids (Figure 7a). This observation was unexpected because co-existence of Tir and a susceptible VirB5 protein on the same plasmid would be predicted to cause self-inhibition of conjugative transfer. Consistent with this idea, detailed analysis of the MPF_T_ plasmids carrying a *tir* homologue revealed the systematic absence of a functional Tir-VirB5 pair (Figure 7b and Table S2). In nine cases, *tir* was disrupted by transposon insertion (Figure 7b and Table S2), suggesting loss of function. Among plasmids encoding a full-length Tir protein, either no VirB5 homologue could be identified or the encoded VirB5 carried the GIIV variant N-terminal sequence that confers resistance to Tir-mediated inhibition (Table S2). Remarkably, only a single exception was identified (NZ_CP059057.1), an IncF plasmid encoding both an intact Tir protein and a VirB5 homologue carrying the canonical GIPV motif. Possible explanations for this apparent incompatibility include loss of *tir* expression, for instance through promoter inactivation, or loss of the plasmid conjugative activity. Analysis of the prevalence and diversity of the N-terminal GXXV motif among VirB5 proteins encoded by MPF_T_ plasmids showed that GIPV is the predominant variant in most incompatibility groups, with the IncX plasmids displaying the greatest diversity (Figure S7). IncN plasmids were a notable exception: GIPV is absent, and VirB5 predominantly carried GIIV or GVVV. Together, these observations indicate an apparent negative association between Tir and Tir-susceptible VirB5 motifs in MPF_T_ plasmids, consistent with VirB5 being the physiological target of Tir.

## Discussion

Our study uncovers the molecular basis of Tir-mediated fertility inhibition, first described decades ago through its ability to restrict the transfer of the IncP plasmid RP4. We show that Tir selectively blocks the dissemination of MPF_T_ conjugative plasmids by targeting VirB5, a conserved component of the conjugative pilus tip and characteristic of this MPF family. Our findings further indicate that Tir primarily acts *in trans* against competing plasmids rather than controlling the transfer of the plasmid from which it is encoded. Consistent with this view, restoration of an intact *tir* allele in the IncL plasmid pOXA-48 had no detectable effect on conjugation, arguing against a general role for Tir as an autoinhibitor and supporting a model in which Tir functions principally as a factor of inter-plasmid competition. This result is readily explained by the mechanism we describe. pOXA-48 uses an MPF_I_ conjugative system and does not encode a canonical VirB5, so the target through which Tir restricts transfer is absent from its own machinery. Any effect of Tir on pOXA-48 transfer would therefore necessarily involve a distinct pathway.

The frequent interruption of *tir* among plasmids, particularly in pOXA-48, may appear counterintuitive given the competitive advantage that Tir is thought to confer against co-resident plasmids. pOXA-48 is thought to have evolved from a pEL60-like IncL/M plasmid originally identified in the plant pathogen *Erwinia amylovora*, which lacks known antibiotic resistance determinants, following insertion of the Tn*1999* transposon carrying *bla*_OXA-48_ into the *tir* gene (38). In this ancestral plant-associated context, an intact *tir* gene may have provided a competitive advantage during plasmid coexistence. However, following the acquisition of *bla*_OXA-48_, the selective benefit conferred by carbapenem resistance may have outweighed the loss of this function. Alternatively, *tir* disruption may itself be beneficial in clinical settings. Because Tir inhibits the conjugation of co-resident plasmids, its loss would allow the transfer of other plasmids that may also carry antibiotic resistance genes. Under antibiotic pressure, this may favor the co-transfer and co-dissemination of multiple resistance determinants within bacterial populations. Together, these observations suggest that Tir is not essential for plasmid success in all ecological contexts, although the selective pressures governing its retention or loss remain to be determined.

Tir belongs to the CPBP superfamily of glutamic intramembrane proteases whose characterized members typically recognize and cleave short terminal peptide motifs in substrate proteins (24). In eukaryotes, the CAAX protease Rce1 cleaves prenylated proteins after recognition of a C-terminal CAAX motif, thereby promoting subsequent maturation and membrane association (31). In bacteria, the best-characterized example is the *Myxococcus xanthus* protease MrtX, which processes the cell-surface receptor TraA, thereby promoting its anchoring and function at the cell surface (39). In all characterized CPBP systems to date, proteolytic processing is associated with substrate maturation and activation. Tir appears fundamentally different, as its activity results in inhibition rather than functionalization of VirB5. The requirement of conserved CPBP catalytic residues (Figure 3e), the structural prediction placing the VirB5 GXXV motif in the Tir catalytic pocket (Figure 6c), the positioning of the Pro4-Val5 peptide bond of TrwJ_B5_ at the catalytic center upon alignment with the Rce1 protease MmRce1, which suggests cleavage after the proline (Figure S4), and the strong phenocopy produced by N-terminal GIP deletion of VirB5 (Figure S5) together constitute converging indirect evidence for a proteolytic mechanism, consistent with the known activities of CPBP-family enzymes. If Tir cleaves VirB5, this might occur on the mature protein, after its translocation to the periplasm. Such a scenario could be compatible with the predicted topology of Tir. The N-terminal YPet fusion retained full activity (Figure 3c, Figure S1a), which may indicate a cytoplasmic N terminus. Given the seven predicted transmembrane helices, the C-terminus would then face the periplasm. In the AlphaFold3 model, this orientation would place the more open end of the Tir channel, and possibly its catalytic site, toward the periplasm (Figure 3d). Although this topology remains to be validated experimentally, these observations raise the possibility that Tir acts on VirB5 after Sec-dependent removal of its signal peptide.

From an evolutionary perspective, the mode of action of Tir may appear unexpectedly minimal. Rather than degrading its target, Tir appears to act on a single short motif, which might seem a less efficient way to neutralize VirB5. However, VirB5 sequences are highly diverse, as are those of other T4SS components, which would make it difficult for an inhibitor to target a broad range of systems. Tir overcomes this limitation by targeting the N-terminal GXPV sequence of VirB5, which is highly conserved compared with the rest of the protein (Figure S7). This motif is also essential, as its deletion impacts VirB5 activity (Figure S5), suggesting that its conservation is functionally constrained. Tir thus illustrates a general principle of toxin biology: toxins often target essential cellular functions or functionally constrained regions of their substrates, potentially limiting the emergence of resistance mutations that would compromise target function (40). By targeting a functionally critical region of an essential component of the conjugative machinery, Tir can inhibit a broad range of MPF_T_ systems while imposing strong constraints on the emergence of resistance. However, our findings reveal a more complex evolutionary scenario. Although the GXPV sequence is highly prevalent and functionally important, naturally occurring VirB5 variants carrying alternative residues at this position, such as GIIV or GVIV, retain full functionality while conferring resistance to Tir. This indicates that substitutions within this motif can be tolerated without compromising VirB5 function, thereby providing a potential evolutionary route to Tir resistance. The coexistence of a highly prevalent, functionally important target motif and naturally occurring functional variants that escape Tir recognition raises intriguing questions about the evolutionary constraints shaping VirB5 diversification and the selective pressures governing the maintenance and spread of Tir susceptibility.

How Tir ultimately blocks conjugation remains an open question. In addition to abolishing plasmid transfer, Tir also prevents infection by the plasmid-dependent phage PRD1. Given that PRD1 adsorption may occur at the tip of the conjugative pilus (41), the simultaneous loss of conjugative transfer and phage susceptibility is compatible with two non-exclusive models. Tir may either impair assembly of the pilus itself or alter the structure and function of the VirB5-containing pilus-tip complex. VirB5 is an essential component of the conjugative machinery, and modification of its N terminus could compromise its incorporation into the pilus-tip complex, thereby preventing assembly of a functional pilus. Alternatively, pilus assembly may proceed normally but yield a pilus carrying a modified VirB5 at its distal tip. In this scenario, Tir would not prevent formation of the conjugative appendage itself but would specifically alter the properties of the pilus-tip complex, resulting in an otherwise assembled pilus defective for productive interactions with recipient cells and bacteriophages. Structural studies have shown that VirB5 forms a pentameric complex at the distal end of the MPF_T_ pilus, where the GIPV motif identified here is positioned at the extreme tip of the structure (20). If Tir cleaves this exposed motif, it could impair the ability of the pilus tip to engage recipient cells or phage particles without necessarily preventing pilus assembly. This hypothesis is supported by the phenotype of a VirB5 variant designed to mimic a potential Tir-mediated processing event (Figure S5). This variant exhibited strongly reduced conjugation frequency and no longer supported PRD1 infection, closely recapitulating the phenotypes observed upon Tir production. Although direct evidence for VirB5 processing by Tir is still lacking, these findings highlight the functional importance of the exposed N terminus of VirB5. In addition to its contribution to pilus assembly, this region may therefore play a direct role in mediating interactions with recipient cells during conjugation and with phage particles during infection.

Beyond its role in plasmid competition, Tir may have broader ecological consequences. By targeting VirB5, Tir not only restricts the dissemination of competing MPF_T_ plasmids but also prevents infection by plasmid-dependent phages that exploit the same conjugative machinery. Thus, a single plasmid-encoded factor simultaneously interferes with two major routes of horizontal genetic exchange: plasmid transfer and phage infection. Whether protection against phage predation represents a selected function of Tir or a beneficial consequence of fertility inhibition remains unknown. Nevertheless, our findings reveal how competition between plasmids can indirectly shape bacterial susceptibility to plasmid-dependent phages through modification of a shared molecular target.

## Methods

### Bacterial strains, plasmids and growth

Bacterial strains are listed in Table S3, plasmids in Table S4, and oligonucleotides in Table S5. Gene deletion on the pOXA-48 plasmid used λRed recombination (42, 43). Modified pOXA-48 plasmids were transferred to the background strain *E. coli* K12 MG1655 by conjugation. The resistance cassette were removed using the site-specific recombination of the Flp recombinase from pCP20 plasmid (42). Plasmid cloning was performed by Gibson Assembly (44). Strains and plasmids were verified by Sanger sequencing (Eurofins Genomics and Microsynth). Cells were grown at 37°C in Luria-Bertani (LB) broth or M9 medium supplemented with glucose (0.2%) and casamino acid (0.4%) (M9-CASA). When appropriate, supplements were used in the following concentrations: Ampicillin (Ap) 100 µg/mL, Chloramphenicol (Cm) 20 µg/mL, Kanamycin (Kan) 50 µg/mL, Streptomycin (St) 20 µg/mL, Erythromycin (Erm) (50 µg/mL), Tetracycline (Tc) 10 µg/mL.

### Conjugation assays

Overnight cultures grown in LB medium of recipient and donor cells were normalized to an OD_600_=2. 100 µL of donor cells and 100 µL of recipient cells were mixed and 100 µL dropped on a filter (MF Membrane Filters-0.45 μm HA-Ref HAWP02500 Millipore) placed on LB-agar medium. Conjugation mixes were incubated for 150 min at 37°C, then resuspended into 1 mL of LB medium, serial diluted, and plated on LB-agar supplemented with antibiotics to select recipients and transconjugants. Transfer frequency was estimated by calculating the percentage of the ratio of transconjugants over the number of transconjugants and recipients.

### Fluorescence microscopy

Ten microliters of overnight cultures grown in M9-CASA medium at 37°C were spotted on 1% agarose pad prepared with M9-CASA medium on microscope slides (45) and imaged immediately. Wide-field fluorescence microscopy was performed using an Eclipse Ti-E microscope (Nikon) equipped with x100/1.45 oil Plan Apo Lambda oil-immersion objective, an ORCA-Fusion CMOS camera (Hamamatsu), and NIS-Elements software for image acquisition. Fluorescence images were acquired using a Spectra X LED illumination system at 50% power with excitation wavelengths of 488 nm and 560 nm. Exposure times were set to 100 ms for Ypet fluorescence and 50 ms for phase-contrast imaging.

Quantitative image analysis was performed using Fiji with the MicrobeJ plugin (46). Cells outline was automatically detected by MicrobeJ and manually inspected and corrected when necessary. Heat maps of cell fluorescence intensity were extracted and plotted automatically using MicrobeJ.

### Alphafold analysis

To identify proteins potentially interacting with Tir across different plasmids, we used HInt (Homology by Interaction) (23) to screen Tir against the complete proteomes of the tested plasmids. HInt screenings were performed using AlphaFold 3 on four NVIDIA RTX 4500 Ada GPUs. Predicted protein-protein interactions were ranked according to the iQ-score, a metric selected by HInt based on its ability to discriminate experimentally validated interactions from negative controls. Higher iQ-scores indicate greater confidence in the predicted interaction. Protein-protein interaction models between VirB5 and Tir were generated using AlphaFold3 server.

### Phage infection assays

LB agar plates were overlaid with 3 mL of soft LB agar (9g/L agar, 10 mM CaCl_2_) containing 10^7^ bacterial cells from an overnight culture. Serial tenfold dilutions of a PRD1 phage stock were spotted onto the bacterial lawn and allowed to dry. Plates were incubated at 37°C to allow bacterial growth and phage infection. PRD1 infectivity was assessed using a qualitative infectivity index. An index of 0 corresponded to the absence of visible lysis at all phage concentrations. An index of 1 indicated lysis only with the undiluted phage stock. Indices from 2 to 7 corresponded to visible lysis observed up to phage dilutions of 10^−1^ to 10^−6^, respectively.

### Bioinformatic analyses

All plasmid sequences and associated metadata were retrieved from the PLSDB database (2024_05_31_v2) (47, 48). The mobility of each plasmid was predicted using MacSyFinder v2.1.6 with default parameters (--db-type ordered_replicon; --replicon-topology circular) and the T4SS models implemented in ConjScan v2.0.2 (49). Incompatibility group of IncL/M plasmids were identified using PlasmidFinder v3.0.1 with database version v2.2.0 (50). Only plasmids assigned to a defined MPF type by MacSyFinder ConjScan were retained, yielding a dataset of 20,360 plasmids. Plasmids lacking a well-defined incompatibility group were subsequently excluded, resulting in a final dataset of 9,267 plasmids (See Supplementary data 1 for NUCCORE_ACC IDs).

To avoid missing annotated genes, Tir homologues were identified by tblastn searches performed on each DNA plasmid sequences using the amino acid sequence of reconstructed Tir protein from pOXA-48 as query (BLAST+ v2.2.28 (51), E-value<10^−6^). Hits sharing more than 60% amino-acid identity with the query sequence were considered Tir homologues. Tir homologues were classified as complete when they covered more than 90% of the Tir reference sequence; otherwise, they were classified as truncated/incomplete. VirB5 proteins were identified using hmmsearch search (HMMER v3.4 (52); default parameters, Evalue < 0.05) with the Pfam profile PF07996. Hits with a model coverage superior to 75% were considered homologs.

Of the 1,752 *tir*-positive plasmids, 1,067 encoded a complete Tir and 685 a truncated or interrupted homologue. Phylogenetic analysis was restricted to complete Tir homologues and included the restored Tir from pOXA-48. Sequences were clustered with MMSeq2 v17.b804f (cluster --min-seq-id 0.98 -c 0.90). Multiple sequence alignments of the annotated protein sequences were performed with MAFFT v7.526 (L-INS-i) (53). Amino-acids were replaced by their respective codons and the resulting nucleotide alignment was cleaned with ClipKit (v2.14.0 -m kpic) (54). Maximum-likelihood trees were generated with IQtree v 3.1.2 (-B 1000) and visualized with TreeViewer.

## Acknowledgments

The authors thank D. Mazel, V. Burrus, B. Doublet, T. Kjaergaard Nielsen, S. Rodrigues and C. Guynet for providing conjugative plasmids, and C. Tessa for medium preparation.

## Authors contributions

YB, YM, LC, EC, MEV and SB: experiments and data analysis; YB and CC: bioinformatic analysis; QR and KM: HInt interaction and Alphafold predictions. CL: resources and funding acquisition. SB: conceptualization, funding acquisition, supervision, writing -original draft and figures. All authors contributed to editing the manuscript.

