## supplementary files for "A fertility inhibition protein targets the pilus-tip protein VirB5 to restrict the spread of competing plasmids"

[#] co-last authors

* corresponding author: sarah.bigot@cnrs.fr


### This PDF file includes:

Figure S1 to Figure S7
Table S1 to S5
SI references

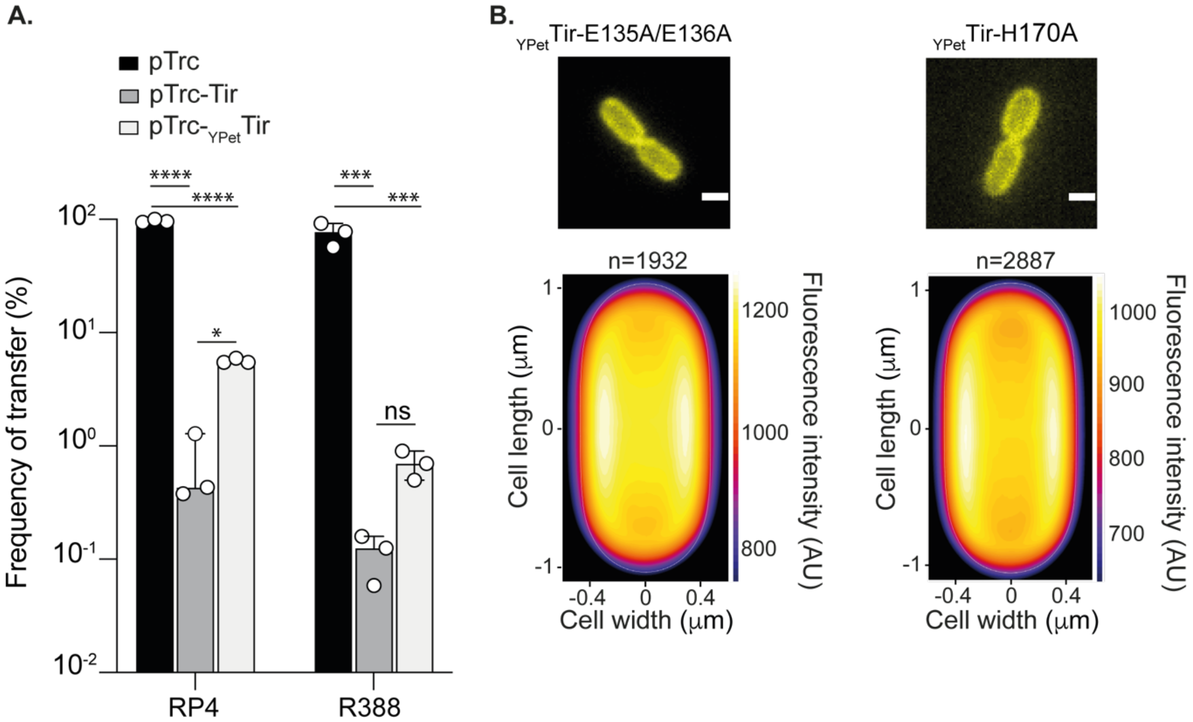


**Figure S1. The YPet-Tir fusion is functional, and catalytic mutations do not alter its subcellular localization.**

**(A)** Conjugative transfer frequencies of RP4 and R388 in donor cells carrying the empty vector or producing the wild type Tir or YPet-Tir fusion. Bars represent the mean ± SD of three independent experiments. Statistical significance was determined using one-way ANOVA followed by a Tukey’s multiple comparisons test. RP4: ****, $P < 0.0001$; *, $P = 0.0246$. R388: *** $P = 0.0003$ and 0.0002; ns, not significant.

**(B)** Representative fluorescence localization of the catalytic mutants YPet-Tir-E135A/E136A (left) and YPet-Tir-H170A (right). The corresponding two-dimensional localization heat maps were generated by aligning and normalizing fluorescence signals from 1,932 and 2,887 cells, respectively, collected from three independent biological replicates. The fluorescence intensity scale is shown on the right. Scale bars, 1 μm.

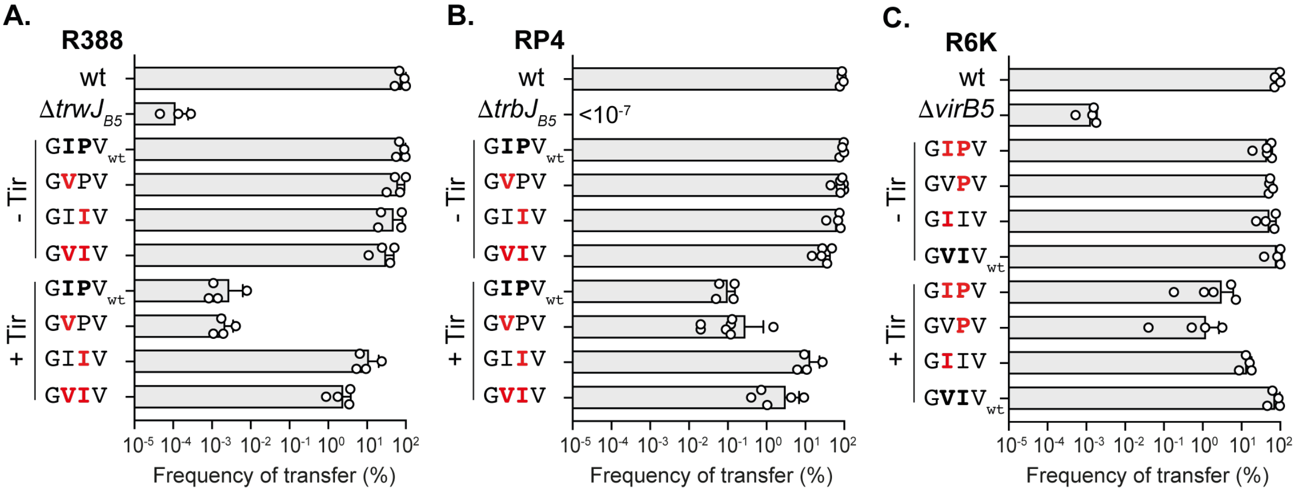


**Figure S2. Effect of N-terminal VirB5 motif variants on Tir-mediated fertility inhibition.**

Conjugative transfer frequencies of **(A)** R388, **(B)** RP4, and **(C)** R6K Δ*virB5* mutants complemented *in trans* with plasmids expressing either the corresponding wild-type VirB5 or the indicated VirB5 variants. Amino acid substitutions relative to the native N-terminal motif are shown in red. Donor cells carried either the empty vector (- Tir) or the Tir expression vector (+ Tir). Bars represent the mean ± SD of at least four independent experiments.

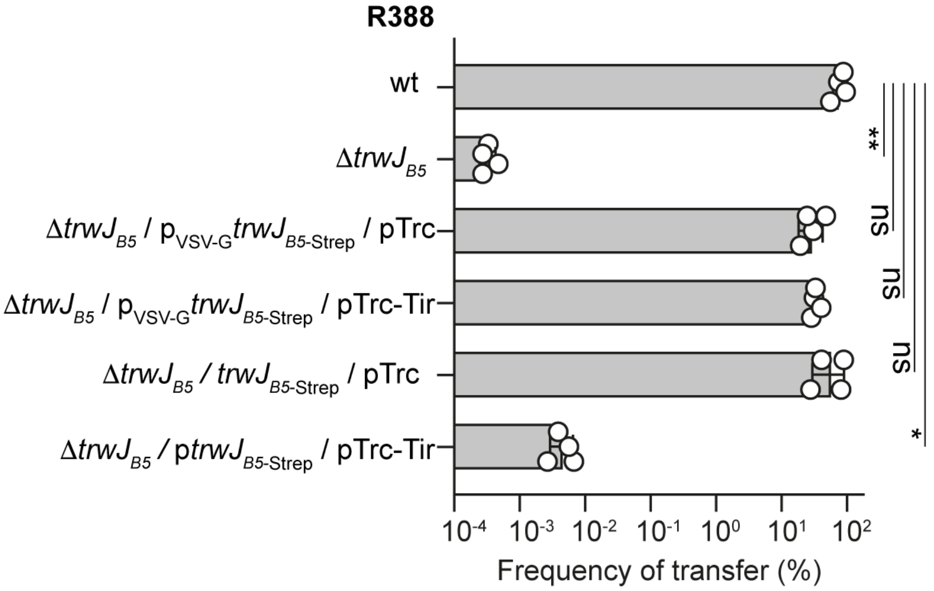


**Figure S3. Tir requires the free N terminus of VirB5.**

Conjugative transfer frequencies of wild-type R388 and the corresponding $\Delta trwJ_{B5}$ mutant. The $\Delta trwJ_{B5}$ mutant was complemented *in trans* with plasmids expressing $trwJ_{B5}$ carrying either both an N-terminal VSV-G tag and a C-terminal Strep tag or only a C-terminal Strep tag. Donor cells carried either the empty vector or the Tir expression vector. Bars represent the mean ± SD of four independent experiments. Statistical significance was determined using a Kruskal-Wallis test followed by Dunn's multiple-comparison test. ns, not significant; *, $P = 0.0477$; **, $P = 0.0027$.

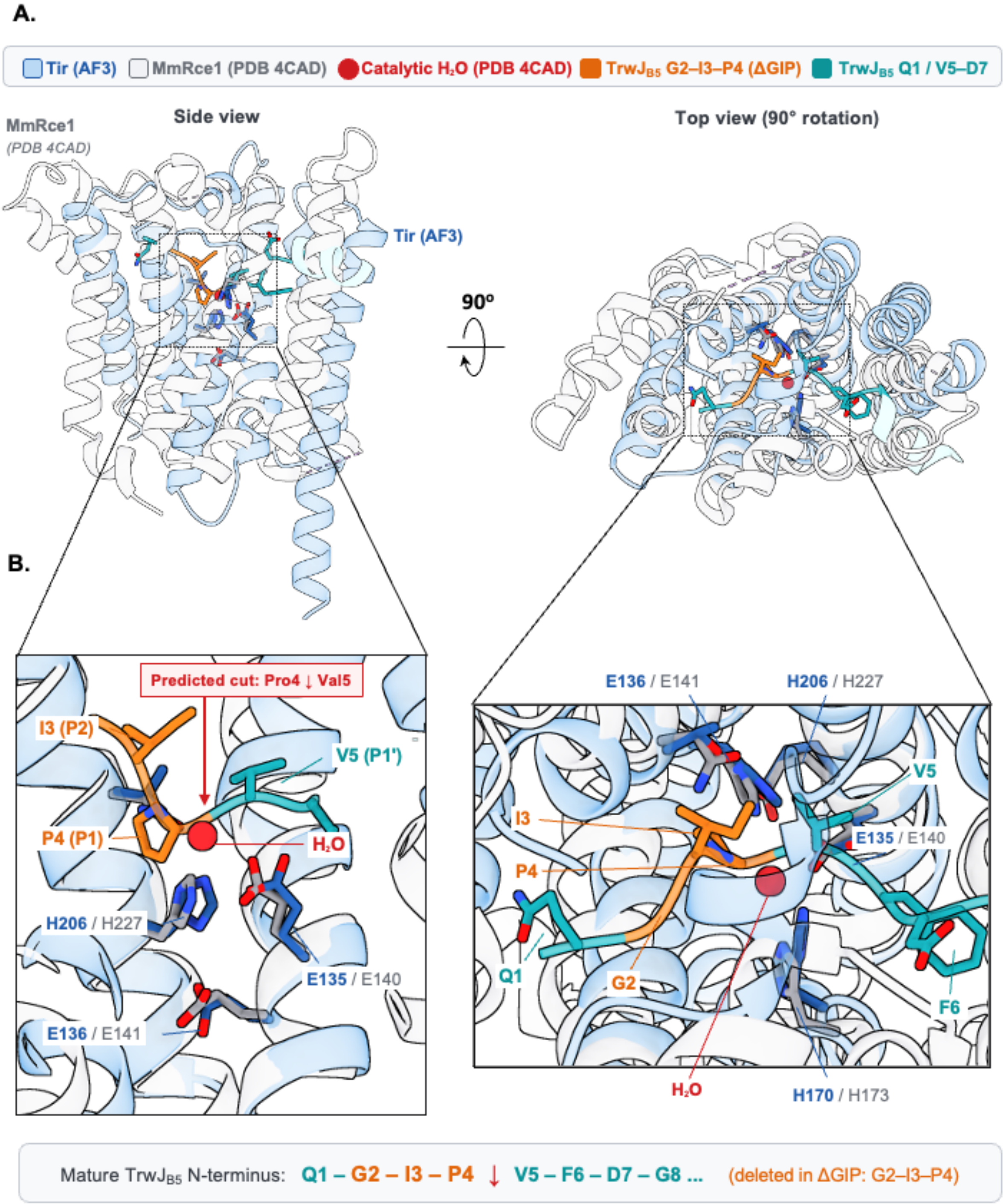


**Figure S4. Structural comparison of Tir/$TrwJ_{B5}$ with MmRce1 (PDB 4CAD) predicts cleavage after Pro4.**

**(A)** Side (left) and 90°-rotated top (right) views of the AlphaFold3 Tir/$TrwJ_{B5}$ model superposed onto the homologous intramembrane protease MmRce1 (PDB 4CAD, conserved core RMSD 1.16 Å, active-site RMSD 0.70 Å).

**(B)** Magnified views of the active site (bottom) highlight the conserved catalytic residues of Tir (dark blue: E135, E136, H170, H206) and MmRce1 (gray: E140, E141, H173, H227), the crystallographic catalytic water of MmRce1 ($H_2O$, red sphere), and the docked $TrwJ_{B5}$ N-terminus (Q1-F6). Pro4 interacts with His206 (2.47 Å) and faces the catalytic water, placing the predicted Pro4↓Val5 cleavage site (red arrow) immediately downstream of the GIP tripeptide deleted in $TrwJ_{B5}$ ΔGIP (bottom schematic).

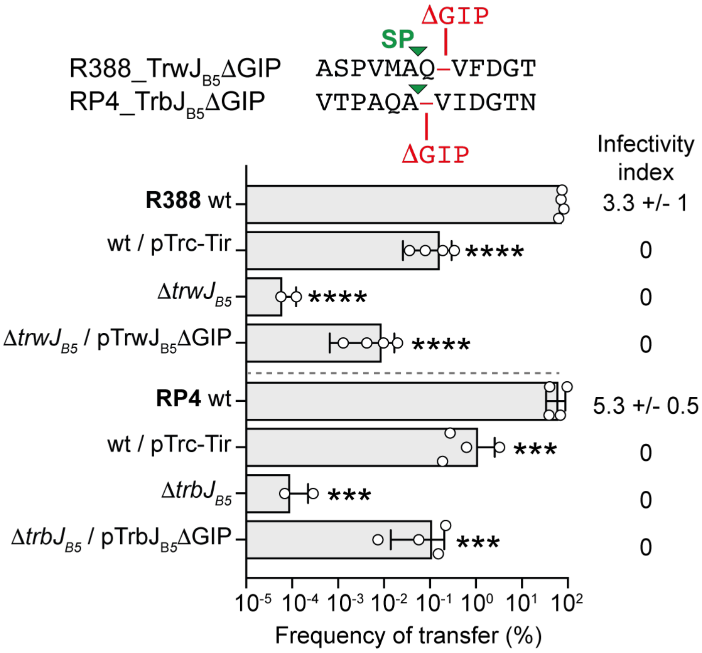


**Figure S5. Deletion of the N-terminal GIP motif of VirB5 impairs conjugative transfer and abolishes susceptibility to PRD1 infection.**
Conjugative transfer frequencies of wild-type R388 and RP4 in the absence or presence of Tir. These values are compared with those of the corresponding Δ*virB5* mutants and Δ*virB5* mutants complemented *in trans* with a plasmid expressing the VirB5ΔGIP variant. The PRD1 infectivity index for each strain is indicated in the right-hand column. Bars represent the mean ± SD of at least four independent experiments. Statistical significance was determined by one-way ANOVA followed by Tukey's multiple-comparison test. ***, $P = 0.0002$; ****, $P < 0.0001$. The schematic at the bottom shows the N-terminal sequences of R388 and RP4 VirB5 proteins, with the predicted signal peptide (SP) cleavage site indicated by a green triangle and the position of the deleted GIP motif highlighted.

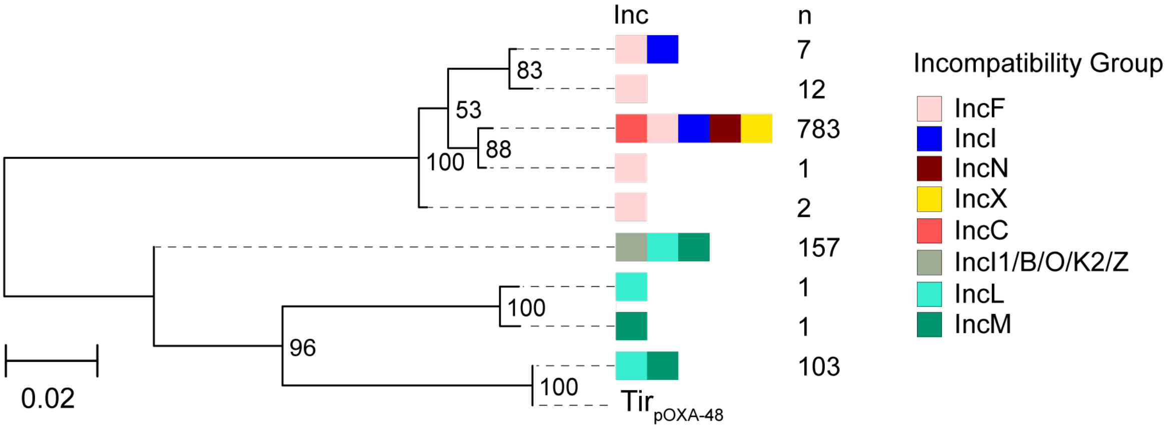


**Figure S6. Phylogeny of Tir homologues.**

Maximum-likelihood tree of full-length Tir homologues clustered at 98% identity 90% coverage. Each leaf is a cluster of identical or nearly identical sequences; colored boxes indicate the incompatibility groups of the plasmids in the cluster and n the number of plasmids it contains. Ultrafast bootstrap support values (1,000 replicates) are shown at nodes. $Tir_{pOXA-48}$ is the restored Tir from pOXA-48 after excision of Tn*1999*. Scale bar, substitutions per site.

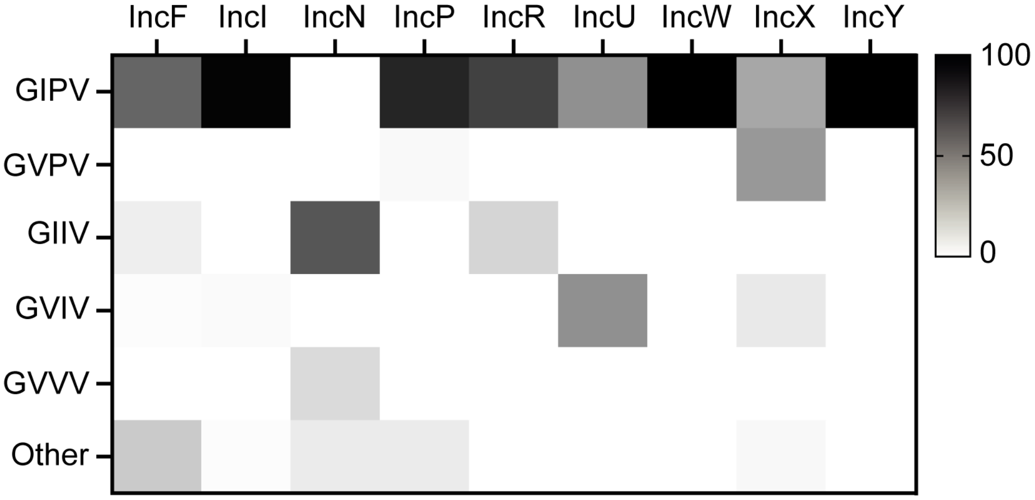


**Figure S7. Repartition of the VirB5 GXXV motif among $MPF_T$ conjugative plasmids.**
Heatmap recapitulating on a grey scale the prevalence of the five most commonly observed sequences among nine plasmid families (GIPV, GVPV, GIIV, GVIV,GVVV). Black, 100% of VirB5 exhibit the motif; white, 0%.

**Table S1: HInt-based Tir interaction screening of sensitive and resistant plasmid-encoded proteins.**

| R388 | iQ_score vs_Tir | RP4 | iQ_score vs_Tir | R6K | iQ_score vs_Tir | RIP113 | iQ_score vs_Tir |
| --- | --- | --- | --- | --- | --- | --- | --- |
| $TrwJ_{B5}$ | **77.1** | $TrbJ_{B5}$ | **74.6** | $PilX5_{B5}$ | **80.3** | $TraC_{B5}$ | **60.9** |
| $TrwL_{B2}$ | **57.2** | ParA | **48.5** | $PilX2_{B2}$ | **54** | $TraB_{B4}$ | **56.2** |
| $TrwN_{B1}$ | **54.6** | KlaC | **46.5** | RS00145 | **50.2** | $TraG_{B11}$ | **50** |
| $TrwM_{B3}$ | **52.6** | KleA | **45.7** | 5S00120 | **49.6** | ccgAII | **46.5** |
| Eex | **51.3** | KlcA | **44.5** | RS00115 | **39.5** | $TraA_{B3}$ | **44.8** |
| $TrwE_{B10}$ | **41.8** | KorF | **44.2** | Cag12 | **37.3** | RS00050 | **40.9** |
| ArdC | **38.9** | RS00100 | **39.2** | RS00195 | **63.6** | $TraE_{B8}$ | **39.3** |
| ResP | **31.4** | RS00105 | **36.0** | $PilX1_{B1}$ | **33.1** | MucB | **36.3** |
| KfrA | **10.1** | TraM | **33.1** | | | RS00125 | **34.6** |
| | | RS00080 | **32.9** | | | RS00130 | **33** |
| | | $TrbC_{B2}$ | **28.8** | | | RS00035 | **24.9** |
| | | KorC | **28.8** | | | RS00040 | **21.5** |
| | | TrbH | **27.2** | | | | |
| | | KfrA | **21.8** | | | | |
| | | TraJ | **16.2** | | | | |
| | | $TrbD_{B3}$ | **11.8** | | | | |

This table summarizes the results of the HInt screening of Tir against the complete proteomes of the RP4 and R388 plasmids. Each plasmid-encoded protein was screened against Tir, and an iQ-score was calculated for each predicted interaction. Proteins not shown in the table did not pass the default HInt filtering criterion of an inter-PAE < 10 Å. For candidate prioritization, interactions with iQ-scores <50 were considered low-confidence predictions (red), scores between 50 and 70 were considered potential interactions (orange), and scores >70 were considered high-confidence predictions (green). R388 (NC_028464.1), RP4 (NZ_PP591959.1), R6K (NZ_LT827129.1) and RIP113 (NZ_PQ358085.1).

**Table S2: $MPF_T$ plasmids carrying the *tir* gene**

| Plasmid | | VirB5 | | Tir | |
|---|---|---|---|---|---|
| Plasmid Accession Number | Incompatibility Group | Protein Accession Number | Motif | Protein Accession Number | *tir* gene |
| NZ_CP059057.1 | IncF | WP_036896485.1 | GIPV | WP_000616807.1 | Full length |
| NZ_CP122642.1 | IncI | WP_001415805.1 | GIPV | WP_001757010.1 | Interrupted |
| NZ_CP081316.1 | IncN | WP_000644929.1 | GVVV | WP_001757010.1 | Interrupted |
| NZ_CP081352.1 | IncN | WP_000644929.1 | GVVV | WP_001757010.1 | Interrupted |
| NZ_OQ401024.1 | IncN | WP_000749362.1 | GIIV | WP_000616807.1 | Full length |
| NZ_OQ821172.1 | IncN | WP_000644929.1 | GVVV | WP_001757010.1 | Interrupted |
| NZ_OQ821175.1 | IncN | WP_000644929.1 | GVVV | WP_001757010.1 | Interrupted |
| NZ_OQ821176.1 | IncN | WP_000644929.1 | GVVV | WP_001757010.1 | Interrupted |
| NZ_OQ821177.1 | IncN | WP_000644929.1 | GVVV | WP_001757010.1 | Interrupted |
| NZ_OQ821178.1 | IncN | WP_000644929.1 | GVVV | WP_001757010.1 | Interrupted |
| NZ_OQ821179.1 | IncN | WP_000644929.1 | GVVV | WP_001757010.1 | Interrupted |
| NZ_LT985276.1 | IncX | Absent | - | WP_000616807.1 | Full length |

**Table S3: strain list.**

| Name | Genotype | Source or construct |
|---|---|---|
| MS388 | *E. coli* K-12 MG1655 *rpsL* ($St^R$) | Lab collection |
| LY832 | MS388 *ilvA::erm* ($St^R$, $Erm^R$) | [1] |
| LY868 | MS388 *ilvA::kan* ($St^R$, $Kan^R$) | [1] |
| LY945 | MS388 *ilvA::cat* ($St^R$, $Cm^R$) | [1] |
| LY827 | MS388 *ilvA::Ap* | [1] |
| DY330 | *W3110 ΔlacU169, gal490, λcI857, Δ(cro-bioA)* | [2] |
| DH5α | $F^-$ *endA1 glnV44 thi-1 recA1 relA1 gyrA96 deoR nupG purB20* φ80d*lacZ*ΔM15 Δ(*lacZYA-argF*)U169, hsdR17($r_K^-$ $m_K^+$), λ | Lab collection |
| LY1844 | MS388 / pOXA-48 IncL ($St^R$, $Ap^R$) (Ω*tir*) | [3] |
| LY1672 | DY330 / pOXA-48 ($Ap^R$) | [3] |
| LY1711 | DY300 / pOXA-48-$parS_{PMT1}$-frt-cat-frt ($Ap^R$ $Cm^R$) | λRed *frt-cat-frt* (OL832/OL833) downstream pOXA-48 *nuc* gene in LY1672 |
| LY1716 | MS388 / pOXA-48-$parS_{PMT1}$-frt-cat-frt ($St^R$, $Ap^R$, $Cm^R$) | LY1711 x MS388 to $St^R$ $Cm^R$ |
| LY1753 | MS388 *ilvA::erm* / pOXA-48-$parS_{PMT1}$-frt-cat-frt -ΔTn*1999* (restored *tir*) ($St^R$, $Cm^R$) | Excision of Tn*1999* from pOXA-48-$parS_{PMT1}$-frt-cat-frt |
| LY1484 | DH5α / R388 IncW ($Kan^R$) | Gift from C. Guynet |
| LY1633 | DH5α / Rs-a IncW ($Kan^R$, $Cm^R$) | Gift from D. Mazel |
| LY1637 | MS388 / RP4 ($St^R$, $Tc^R$, $Ap^R$, $Kan^R$) | [4] |
| LY1638 | DY330 / RP4 ($Tc^R$, $Ap^R$, $Kan^R$) | [4] |
| LY2474 | *E. coli* Nissle / ebTP114 IncI2 ($Kan^R$) | Gift from S. Rodrigues |
| LY1631 | DH5α / R64*drd11* IncI1 ($Tc^R$) | Gift from D. Mazel |
| LY4726 | *E. coli* MG1655 / pOLA52 IncX1 ($Ap^R$) | Gift from T. Kjaergaard Nielsen |
| LY1629 | DH5α / R6K*drd* IncX2 ($Ap^R$) | Gift from D. Mazel |

| | | |
|---|---|---|
| LY1634 | DH5α / RIP113 IncN ($Tc^R$) | Gift from D. Mazel |
| LY5 | MS388 / F-Tn*10* IncFI ($Tc^R$) | [5] |
| LY6 | MS388 *lac-* / F-Tn*10* ($Tc^R$) | [5] |
| LY1632 | DH5α / R100-1 IncFII ($Cm^R$ $Tc^R$) | Gift from D. Mazel |
| LY4400 | *E. coli* K12 J53 / pRCS77 IncHI ($Ap^R$ $Tc^R$ $St^R$) | Gift from B. Doublet |
| LY4398 | *E. coli* K12 C600 / pIP40a IncC ($Ap^R$ $Kan^R$) | Gift from B. Doublet |
| LY4372 | *E. coli* MG1655 / pVC594 IncC ($Cm^R$) | Gift from V. Burrus |
| LY4397 | *E. coli* K12 J53 / pRA1 IncA ($Tc^R$) | Gift from B. Doublet |
| LY2045 | MS388 / RP4 / pOXA-48-$parS_{PMT1}$-frt-cat-frt ($St^R$, $Ap^R$, $Cm^R$ $Tc^R$, $Kan^R$) | LY1716 x LY1637 to $Tc^R$ $Cm^R$ |
| LY2044 | MS388 / RP4 / pOXA-48-$parS_{PMT1}$-frt-cat-frt -ΔTn*1999* ($St^R$, $Ap^R$, $Cm^R$ $Tc^R$, $Kan^R$) | LY1753 x LY1637 to $Tc^R$ $Cm^R$ |
| LY1990 | MS388 *ilvA::Ap* / pTrc99a-Gm ($St^R$, $Ap^R$, $Gm^R$) | Transformation LY827 with pBG57 |
| LY1991 | MS388 *ilvA::Ap* / pTrc99a-Tir ($St^R$, $Ap^R$, $Gm^R$) | Transformation LY827 with pBG58 |
| LY1992 | MS388 *ilvA::cat* / pTrc99a-Gm ($St^R$, $Cm^R$, $Gm^R$) | Transformation LY945 with pBG57 |
| LY1993 | MS388 *ilvA::cat* / pTrc99a-Tir ($St^R$, $Cm^R$, $Gm^R$) | Transformation LY945 with pBG58 |
| LY2215 | MS388 / pTrc99a-Gm ($St^R$, $Gm^R$) | Transformation MS388 with pBG57 |
| LY2216 | MS388 / pTrc99a-Gm-Tir ($St^R$, $Gm^R$) | Transformation MS388 with pBG57 |
| LY2218 | MS388 / R388 ($St^R$ $Kan^R$) | LY1484 x MS388 to $St^R$ $Kan^R$ |
| LY2156 | MS388 *ilvA::Ap* / pTrc99a-Gm / R388 ($St^R$, $Ap^R$,$Gm^R$, $Kan^R$) | LY1484 x LY1990 to $Kan^R$ $Gm^R$ |
| LY2255 | MS388 / pTrc99a-Gm / R388 ($St^R$, $Gm^R$, $Kan^R$) | LY2218 x LY2215 to $Kan^R$ $Gm^R$ |
| LY2157 | MS388 *ilvA::Ap* / pTrc99a-Tir / R388 ($St^R$, $Ap^R$, $Gm^R$, $Kan^R$) | LY1484 x LY1991 to $Kan^R$ $Gm^R$ |
| LY2256 | MS388 / pTrc99a-Tir / R388 ($St^R$, $Gm^R$, $Kan^R$) | LY2218 x LY2216 to $Kan^R$ $Gm^R$ |
| LY2021 | MS388 *ilvA::Ap* / pTrc99a-Gm / Rs-a ($St^R$, $Ap^R$,$Gm^R$, $Kan^R$, $Cm^R$) | LY633 x LY1990 to $Cm^R$ $Gm^R$ |
| LY2022 | MS388 *ilvA::Ap* / pTrc99a-Tir / Rs-a ($St^R$, $Ap^R$,$Gm^R$, $Kan^R$, $Cm^R$) | LY633 x LY1991 to $Cm^R$ $Gm^R$ |
| LY1912 | MS388 / pTrc99a-Gm / RP4 ($St^R$, $Gm^R$, $Tc^R$, $Ap^R$, $Kan^R$) | Transformation LY1637 with pBG57 |
| LY1989 | MS388 / pTrc99a-Tir / RP4 ($St^R$, $Gm^R$, $Tc^R$, $Ap^R$, $Kan^R$) | Transformation LY1637 with pBG58 |
| LY4775 | MS388 / pTrc99a-Gm / ebTP114 ($St^R$, $Gm^R$, $Kan^R$) | LY2474 x LY2215 to $Kan^R$ $Gm^R$ |
| LY4776 | MS388 / pTrc99a-Tir / ebTP114 ($St^R$, $Gm^R$, $Kan^R$) | LY2474 x LY2216 to $Kan^R$ $Gm^R$ |
| LY2017 | MS388 *ilvA::Ap* / pTrc99a-Gm / R64drd11 ($St^R$, $Gm^R$, $Tc^R$, $Ap^R$) | LY1631 x LY1990 to $Tc^R$ $Gm^R$ |
| LY2018 | MS388 *ilvA::Ap* / pTrc99a-Tir / R64drd11 ($St^R$, $Gm^R$, $Tc^R$, $Ap^R$) | LY1631 x LY1991 to $Tc^R$ $Gm^R$ |
| LY4743 | MS388 / pTrc99a-Gm / pOLA52 ($St^R$, $Gm^R$, $Ap^R$) | LY4726 x MS388 to $St^R$ $Ap^R$ and transformation with pBG57 |
| LY4744 | MS388 / pTrc99a-Tir / pOLA52 ($St^R$, $Gm^R$, $Ap^R$) | LY4726 x MS388 to $St^R$ $Gm^R$ and transformation with pBG58 |
| LY2015 | MS388 *ilvA::cat* / pTrc99a-Gm / R6K*drd* ($St^R$, $Cm^R$, $Gm^R$, $Ap^R$) | LY1629xLY1992 to $Ap^R$ $Gm^R$ |
| LY2016 | MS388 *ilvA::cat* / pTrc99a-Tir / R6K*drd* ($St^R$, $Cm^R$, $Gm^R$, $Ap^R$) | LY1629xLY1993 to $Ap^R$ $Gm^R$ |
| LY2023 | MS388 *ilvA::Ap* / pTrc99a-Gm / RIP113 ($St^R$, $Ap^R$, $Gm^R$, $Tc^R$) | LY1634xLY1990 to $Tc^R$ $Gm^R$ |
| LY2024 | MS388 *ilvA::Ap* / pTrc99a-Tir / RIP113 ($St^R$, $Ap^R$, $Gm^R$, $Tc^R$) | LY1634xLY1991 to $Tc^R$ $Gm^R$ |
| LY4504 | MS388 / pTrc99a-Gm / pRCS77 ($St^R$, $Gm^R$, $Ap^R$ $Tc^R$) | LY4400 x LY2215 to $Ap^R$ $Gm^R$ |
| LY4505 | MS388 / pTrc99a-Tir / pRCS77 ($St^R$, $Gm^R$, $Ap^R$ $Tc^R$) | LY4400 x LY2216 to $Ap^R$ $Gm^R$ |
| LY2019 | MS388 *ilvA::Ap* / pTrc99a-Gm / R100-1 ($St^R$, $Ap^R$, $Gm^R$, $Cm^R$, $Tc^R$) | LY1632xLY1990 to $Tc^R$ $Gm^R$ |
| LY2020 | MS388 *ilvA::Ap* / pTrc99a-Tir / R100-1 ($St^R$, $Ap^R$, $Gm^R$, $Cm^R$, $Tc^R$) | LY1632xLY1991 to $Tc^R$ $Gm^R$ |
| LY1987 | MS388 / pTrc99a-Gm / F-Tn*10* ($St^R$, $Gm^R$, $Tc^R$) | Transformation LY5 with pBG57 |
| LY1988 | MS388 / pTrc99a-Tir / F-Tn*10* ($St^R$, $Gm^R$, $Tc^R$) | Transformation LY5 with pBG58 |
| LY4486 | MS388 / pTrc99a-Gm / pIP40a ($St^R$, $Gm^R$, $Cm^R$) | LY4372 x LY2215 to $Cm^R$ $Gm^R$ |
| LY4487 | MS388 / pTrc99a-Tir / pIP40a ($St^R$, $Gm^R$, $Cm^R$) | LY4372 x LY2216 to $Cm^R$ $Gm^R$ |
| LY4480 | MS388 / pTrc99a-Gm / pVC594 ($St^R$, $Gm^R$, $Cm^R$) | LY4372 x LY2215 to $Cm^R$ $Gm^R$ |

| | | |
|---|---|---|
| LY4481 | MS388 / pTrc99a-Tir / pVC594 ($St^R$, $Gm^R$, $Cm^R$) | LY4372 x LY2216 to $Cm^R$ $Gm^R$ |
| LY4484 | MS388 / pTrc99a-Gm / pRA1 ($St^R$, $Gm^R$, $Tc^R$) | LY4397 x LY2215 to $Tc^R$ $Gm^R$ |
| LY4485 | MS388 / pTrc99a-Tir / pRA1 ($St^R$, $Gm^R$, $Tc^R$) | LY4397 x LY2216 to $Tc^R$ $Gm^R$ |
| LY2026 | MS388 / pTrc99a-Ypet-Tir ($St^R$, $Gm^R$) | Transformation MS388 with pBG61 |
| LY2536 | MS388 / pTrc99a-$Tir_{E135A/E136A}$ ($St^R$, $Gm^R$) | Transformation MS388 with pBG75 |
| LY2324 | MS388 / pTrc99a-Ypet-$Tir_{E135A/E136A}$ ($St^R$, $Gm^R$) | Transformation MS388 with pLC1 |
| LY2387 | MS388 / pTrc99a-$Tir_{H170A}$ ($St^R$, $Gm^R$) | Transformation MS388 with pLC4 |
| LY2344 | MS388 / pTrc99a-Ypet-$Tir_{H170A}$ ($St^R$, $Gm^R$) | Transformation MS388 with pLC3 |
| LY2537 | MS388 / pTrc99a-$Tir_{E135A/E136A}$ / RP4 ($St^R$, $Gm^R$, $Tc^R$, $Kan^R$, $Ap^R$) | LY1637 x LY2536 to $Gm^R$ $Ap^R$ |
| LY2325 | MS388 / pTrc99a-$Tir_{H170A}$ / RP4 ($St^R$, $Gm^R$, $Tc^R$, $Kan^R$, $Ap^R$) | Transformation LY1637 with pLC4 |
| LY2538 | MS388 / pTrc99a-$Tir_{E135A/E136A}$ / R388 ($St^R$, $Gm^R$, $Kan^R$) | LY2218 x LY2536 to $Gm^R$ $Kn^R$ |
| LY2396 | MS388 / pTrc99a-$Tir_{H170A}$ / R388 ($St^R$, $Gm^R$, $Kan^R$) | LY1484 X LY2387 to $Gm^R$ $Kn^R$ |
| LY2174 | DH5α / ColE1 | Gift from F. de la Cruz |
| LY2176 | DH5α / CloDF13 | Gift from F. de la Cruz |
| LY2241 | MS388 / pRL443 / ColE1 / pTrc99a-Gm ($St^R$, $Ap^R$, $Tc^R$, $Kan^R$, $Gm^R$) | LY2220 x LY2215 to $St^R$, $Kan^R$ |
| LY2242 | MS388 / pRL443 / ColE1 / pTrc99a-Tir-Gm ($St^R$, $Ap^R$, $Tc^R$, $Kan^R$, $Gm^R$) | LY2220 x LY2216 to $St^R$, $Kan^R$ |
| LY1701 | DY330 / RP4-Δ*Ap*::frt-c*at*-frt ($Tc^R$, $Kan^R$, $Cm^R$) | λRed *frt-cat-frt* (OL845/OL846) in place of $Ap^R$ on LY1638 |
| LY1702 | MS388 / RP4-Δ*Ap*::frt-c*at*-frt ($St^R$, $Tc^R$, $Kan^R$, $Cm^R$) | LY1701 x MS388 to $St^R$ $Kan^R$ $Ap^S$ |
| LY2267 | MS388 / RP4-Δ*Ap*::frt-*cat*-frt / pTrc99a-Gm ($St^R$, $Tc^R$, $Kan^R$, $Cm^R$, $Gm^R$) | LY1702 x LY2215 to $Kan^R$ $Gm^R$ |
| LY2268 | MS388 / RP4-Δ*Ap*::frt-*cat*-frt / pTrc99a-Tir-Gm ($St^R$, $Tc^R$, $Kan^R$, $Cm^R$, $Gm^R$) | LY1702 x LY2216 to $Kan^R$ $Gm^R$ |
| LY2245 | MS388 / RP4-Δ*Ap*::frt-*cat*-frt / CloDF13 / pTrc99a-Gm ($St^R$, $Tc^R$, $Kan^R$, $Cm^R$, $Ap^R$, $Gm^R$) | Transformation LY2267 with CloDF13 |
| LY2246 | MS388 / RP4-Δ*Ap*::frt-*cat*-frt / CloDF13 / pTrc99a-Tir-Gm ($St^R$, $Tc^R$, $Kan^R$, $Cm^R$, $Ap^R$, $Gm^R$) | Transformation LY2268 with CloDF13 |
| LY1488 | BWR / pRL443 (RP4-$Kn^S$) ($Ap^R$, $Tc^R$) | Gift from Catherine Guynet |
| LY2220 | DH5α / pRL443 / ColE1 ($Ap^R$, $Tc^R$, $Kan^R$) | LY1488 x LY2174 to $Kan^R$, $Tc^R$ |
| LY2260 | MS388 / F-Tn10 / ColE1 / pTrc99a-Gm ($St^R$, $Tc^R$, $Kan^R$, $Gm^R$) | Transformation LY1987 with ColE1 |
| LY2261 | MS388 / F-Tn10 / ColE1 / pTrc99a-Tir-Gm ($St^R$, $Tc^R$, $Kan^R$, $Gm^R$) | Transformation LY1988 with ColE1 |
| LY2262 | MS388 / F-Tn10 / CloDF13 / pTrc99a-Gm ($St^R$, $Tc^R$, $Ap^R$, $Gm^R$) | Transformation LY1987 with CloDF13 |
| LY2263 | MS388 / F-Tn10 / CloDF13 / pTrc99a-Tir-Gm ($St^R$, $Tc^R$, $Ap^R$, $Gm^R$) | Transformation LY1988 with CloDF13 |
| LY3125 | DY330 / R388 ($Kan^R$) | LY2218 x DY330 to $Kan^R$ lac- |
| LY4118 | MS388 $Nal^R$ ($St^R$, $Nal^R$) | Spontaneous mutant isolated of MS388 on $Nal^{20}$ |
| LY846 | MS388 *ilvA*::*ery* ($St^R$, $Ery^R$) | |
| LY1543 | MC1061 *galK*::pB*iofab-parB(pMT1)-mcherry-kan* / pESBL IG_*hp23::parS*(pMT1) ($Kan^R$, $Ap^R$) | Gift from Y. Yamaichi |
| LY5025 | MS388 / pESBL-Ap / pTrc99a-Gm ($St^R$, $Ap^R$, $Gm^R$) | LY1543 x LY2215 to $Gm^R$ $Ap^R$ |
| LY5026 | MS388 / pESBL-Ap / pTrc99a-Tir-Gm ($St^R$, $Ap^R$, $Gm^R$) | LY1543 x LY2216 to $Gm^R$ $Ap^R$ |
| LY4574 | DY330 / R388-Δ$trwJ_{B5}$::frt-*cat*-frt ($Kan^R$, $Cm^R$) | λRed frt-*cat*-frt (OL2671/OL2672) in place of R388 $trwJ_{B5}$ on LY3125 |
| LY4639 | MS388 / R388-Δ$trwJ_{B5}$::frt-*cat*-frt ($St^R$, $Kan^R$, $Cm^R$) | Conjugation LY4574 x MS388 to $St^R$, $Cm^R$ |
| LY4654 | MS388 / R388-Δ$trwJ_{B5}$::frt ($St^R$, $Kn^R$) | *cat* removal in LY4639 with pCP20 |
| LY4657 | MS388 / R388-Δ$trwJ_{B5}$::frt / $pTrwJ_{B5-wt}$ ($St^R$, $Kan^R$, $Gm^R$) | Transformation LY4654 with $pVirB5_{R388-wt}$ |
| LY4749 | MS388 / R388-Δ$trwJ_{B5}$::frt / $pTrwJ_{B5-GVPV}$ ($St^R$, $Kan^R$, $Gm^R$) | Transformation LY4654 with $pVirB5_{R388-GVPV}$ |
| LY4658 | MS388 / R388-Δ$trwJ_{B5}$::frt / $pTrwJ_{B55-GIIV}$ ($St^R$, $Kan^R$, $Gm^R$) | Transformation LY4654 with $pVirB5_{R388-GIIV}$ |
| LY5096 | MS388 / R388-Δ$trwJ_{B5}$::frt / $pTrwJ_{B5-GVIV}$ ($St^R$, $Kan^R$, $Gm^R$) | Transformation LY4654 with $pVirB5_{R388-GVIV}$ |

| | | |
|---|---|---|
| LY5066 | MS388 / R388-Δ$trwJ_{B5}$::frt / $pTrwJ_{B5\text{-}wt}$ / pTrc99a-Cm ($St^R$, $Kan^R$, $Gm^R$, $Cm^R$) | Transformation LY4657 with pTrc99a-Cm |
| LY5067 | MS388 / R388-Δ$trwJ_{B5}$::frt / $pTrwJ_{B5\text{-}wt}$ / pTrc99a-Tir-Cm ($St^R$, $Kan^R$, $Gm^R$, $Cm^R$) | Transformation LY4657 with pTrc99a-Tir-Cm |
| LY5072 | MS388 / R388-Δ$trwJ_{B5}$:frt / $pTrwJ_{B55\text{-}GVPV}$ / pTrc99a-Cm ($St^R$, $Kan^R$, $Gm^R$, $Cm^R$) | Transformation LY4749 with pTrc99a-Cm |
| LY5073 | MS388 / R388-Δ$trwJ_{B5}$::frt / $pTrwJ_{B5\text{-}GVPV}$ / pTrc99a-Tir-Cm ($St^R$, $Kan^R$, $Gm^R$, $Cm^R$) | Transformation LY4749 with pTrc99a-Tir-Cm |
| LY5068 | MS388 / R388-Δ$trwJ_{B5}$::frt / $pTrwJ_{B5\text{-}GIIV}$ / pTrc99a-Cm ($St^R$, $Kan^R$, $Gm^R$, $Cm^R$) | Transformation LY4658 with pTrc99a-Cm |
| LY5069 | MS388 / R388-Δ$trwJ_{B5}$::frt / $pTrwJ_{B5\text{-}GIIV}$ / pTrc99a-Tir-Cm ($St^R$, $Kan^R$, $Gm^R$, $Cm^R$) | Transformation LY4658 with pTrc99a-Tir-Cm |
| LY5104 | MS388 / R388-Δ$trwJ_{B5}$::frt / $pTrwJ_{B5\text{-}GVIV}$ / pTrc99a-Cm ($St^R$, $Kan^R$, $Gm^R$, $Cm^R$) | Transformation LY5096 with pTrc99a-Cm |
| LY5105 | MS388 / R388-Δ$trwJ_{B5}$::frt / $pTrwJ_{B5\text{-}GVIV}$ / pTrc99a-Tir-Cm ($St^R$, $Kan^R$, $Gm^R$, $Cm^R$) | Transformation LY5096 with pTrc99a-Tir-Cm |
| LY4686 | MS388 / RP4-Δ*Ap*::frt ($St^R$, $Tc^R$, $Kan^R$) | Transformation LY1702 with pCP20 |
| LY4699 | DY330 / RP4-Δ*Ap*::frt ($St^R$, $Tc^R$, $Kan^R$) | LY4686 x DY330 to $Tc^R$, $Lac^-$ |
| LY4764 | MS388 / RP4-Δ*Ap*::frt-Δ$trbJ_{B5}$::frt-*cat*-frt ($St^R$, $Kan^R$, $Tc^R$, $Cm^R$) | λRed frt-*cat*-frt (OL2794/OL2795) in place of RP4 $trbJ_{B5}$ on LY4699, conjugation x MS388 to $St^R$, $Kan^R$, $Cm^R$ |
| LY4779 | MS388 / RP4-Δ*Ap*::frt-Δ$trbJ_{B5}$::frt ($St^R$, $Kan^R$, $Tc^R$) | Transformation LY4764 with pCP20 |
| LY4835 | MS388 / RP4-Δ*Ap*::frt-Δ$trbJ_{B5}$::frt / $pTrbJ_{B5\text{-}wt}$ ($St^R$, $Kan^R$, $Tc^R$, $Gm^R$) | Transformation LY4779 with $pTrbJ_{B5\text{-}wt}$ |
| LY5099 | MS388 / RP4-Δ*Ap*::frt-Δ$trbJ_{B5}$::frt / $pTrbJ_{B5\text{-}GVPV}$ ($St^R$, $Kan^R$, $Tc^R$, $Gm^R$) | Transformation LY4779 with $pTrbJ_{B5\text{-}GVPV}$ |
| LY4836 | MS388 / RP4-Δ*Ap*::frt-Δ$trbJ_{B5}$::frt / $pTrbJ_{B5\text{-}GIIV}$ ($St^R$, $Kan^R$, $Tc^R$, $Gm^R$) | Transformation LY4779 with $pTrbJ_{B5\text{-}GIIV}$ |
| LY5098 | MS388 / RP4-Δ*Ap*::frt-Δ$trbJ_{B5}$::frt / $pTrbJ_{B5\text{-}GVIV}$ ($St^R$, $Kan^R$, $Tc^R$, $Gm^R$) | Transformation LY4779 with $pTrbJ_{B5\text{-}GVIV}$ |
| LY5074 | MS388 / RP4-Δ*Ap*::frt-Δ$trbJ_{B5}$::frt / $pTrbJ_{B5\text{-}wt}$ / pTrc99a-Cm ($St^R$, $Kan^R$, $Tc^R$, $Gm^R$, $Cm^R$) | Transformation LY4835 with pTrc99a-Cm |
| LY5027 | MS388 / RP4-Δ*Ap*::frt-Δ$trbJ_{B5}$::frt / $pTrbJ_{B5\text{-}wt}$ / pTrc99a-Tir-Cm ($St^R$, $Kan^R$, $Tc^R$, $Gm^R$, $Cm^R$) | Transformation LY4835 with pTrc99a-Tir-Cm |
| LY5110 | MS388 / RP4-Δ*Ap*::frt-Δ$trbJ_{B5}$::frt / $pTrbJ_{B5\text{-}GVPV}$ / pTrc99a-Cm ($St^R$, $Kan^R$, $Tc^R$, $Gm^R$, $Cm^R$) | Transformation LY5099 with pTrc99a-Cm |
| LY5111 | MS388 / RP4-Δ*Ap*::frt-Δ$trbJ_{B5}$::frt / $pTrbJ_{B5\text{-}GVPV}$ / pTrc99a-Tir-Cm ($St^R$, $Kan^R$, $Tc^R$, $Gm^R$, $Cm^R$) | Transformation LY5099 with pTrc99a-Tir-Cm |
| LY5076 | MS388 / RP4-Δ*Ap*::frt-Δ$trbJ_{B5}$::frt / $pTrbJ_{B5\text{-}GIIV}$ / pTrc99a-Cm ($St^R$, $Kan^R$, $Tc^R$, $Gm^R$, $Cm^R$) | Transformation LY4836 with pTrc99a-Cm |
| LY5028 | MS388 / RP4-Δ*Ap*::frt-Δ$trbJ_{B5}$::frt / $pTrbJ_{B5\text{-}GIIV}$ / pTrc99a-Tir-Cm ($St^R$, $Kan^R$, $Tc^R$, $Gm^R$, $Cm^R$) | Transformation LY4836 with pTrc99a-Tir-Cm |
| LY5108 | MS388 / RP4-Δ*Ap*::frt-Δ$trbJ_{B5}$::frt / $pTrbJ_{B5\text{-}GVIV}$ / pTrc99a-Cm ($St^R$, $Kan^R$, $Tc^R$, $Gm^R$, $Cm^R$) | Transformation LY5098 with pTrc99a-Cm |
| LY5109 | MS388 / RP4-Δ*Ap*::frt-Δ$trbJ_{B5}$::frt / $pTrbJ_{B5\text{-}GVIV}$ / pTrc99a-Tir-Cm ($St^R$, $Kan^R$, $Tc^R$, $Gm^R$, $Cm^R$) | Transformation LY5098 with pTrc99a-Tir-Cm |
| LY4471 | DY330 / R6K*drd* ($Ap^R$) | LY1629 x DY330 to $Ap^R$ lac- |
| LY4698 | DY330 / R6K*drd*-Δ*virB5*::frt-*kan*-frt ($Ap^R$, $Kan^R$) | λRed frt-*kan*-frt (OL2812/OL2813) in place of R6Kdrd *virB5* on LY4471 |
| LY4751 | MS388 / R6K*drd*-Δ*virB5*::frt-*kan*-frt ($St^R$, $Ap^R$, $Kan^R$) | LY4698 x MS388 to $St^R$, $Ap^R$, $Kan^R$ |
| LY4777 | MS388 / R6Kdrd-Δ*virB5*::frt ($St^R$, $Ap^R$) | Transformtion LY4751 with pCP20 |
| LY4997 | MS388 / R6K*drd*-Δ*virB5*::frt / $pVirB5_{R6Kdrd\text{-}GIPV}$ ($St^R$, $Ap^R$, $Gm^R$) | Transformation LY4777 with $pVirB5_{R6Kdrd\text{-}GIPV}$ |
| LY4788 | MS388 / R6K*drd*-Δ*virB5*::frt / $pVirB5_{R6Kdrd\text{-}GVPV}$ ($St^R$, $Ap^R$, $Gm^R$) | Transformation LY4777 with $pVirB5_{R6Kdrd\text{-}GVPV}$ |
| LY5100 | MS388 / R6K*drd*-Δ*virB5*::frt / $pVirB5_{R6Kdrd\text{-}GIIV}$ ($St^R$, $Ap^R$, $Gm^R$) | Transformation LY4777 with $pVirB5_{R6Kdrd\text{-}GIIV}$ |
| LY4787 | MS388 / R6K*drd*-Δ*virB5*::frt / $pVirB5_{R6Kdrd\text{-}wt}$ ($St^R$, $Ap^R$, $Gm^R$) | Transformation LY4777 with $pVirB5_{R6Kdrd\text{-}wt}$ |

| | | |
|---|---|---|
| LY5013 | MS388 / R6K*drd*-Δ*virB5*::frt / pVirB5$_{R6Kdrd-GIPV}$ / pTrc99a-Cm ($St^R$, $Ap^R$, $Gm^R$, $Cm^R$) | Transformation LY4997 with pTrc99a-Cm |
| LY5014 | MS388 / R6K*drd*-Δ*virB5*::frt / pVirB5$_{R6Kdrd-GIPV}$ / pTrc99a-Tir-Cm ($St^R$, $Ap^R$, $Gm^R$, $Cm^R$) | Transformation LY4997 with pTrc99a-tir-Cm |
| LY5011 | MS388 / R6K*drd*-Δ*virB5*::frt / pVirB5$_{R6Kdrd-GVPV}$ / pTrc99a-Cm ($St^R$, $Ap^R$, $Gm^R$, $Cm^R$) | Transformation LY4788 with pTrc99a-Cm |
| LY5012 | MS388 / R6K*drd*-Δ*virB5*::frt / pVirB5$_{R6Kdrd-GVPV}$ / pTrc99a-Tir-Cm ($St^R$, $Ap^R$, $Gm^R$, $Cm^R$) | Transformation LY4788 with pTrc99a-tir-Cm |
| LY5112 | MS388 / R6K*drd*-Δ*virB5*::frt / pVirB5$_{R6Kdrd-GIIV}$ / pTrc99a-Cm ($St^R$, $Ap^R$, $Gm^R$, $Cm^R$) | Transformation LY5100 with r pTrc99a-Cm |
| LY5113 | MS388 / R6K*drd*-Δ*virB5*::frt / pVirB5$_{R6Kdrd-GIIV}$ / pTrc99a-tir-Cm ($St^R$, $Ap^R$, $Gm^R$, $Cm^R$) | Transformation LY5100 with pTrc99a-tir-Cm |
| LY5009 | MS388 / R6K*drd*-Δ*virB5*::frt / pVirB5$_{R6Kdrd-wt}$ / pTrc99a-Cm ($St^R$, $Ap^R$, $Gm^R$, $Cm^R$) | Transformation LY4787 with pTrc99a-Cm |
| LY5010 | MS388 / R6K*drd*-Δ*virB5*::frt / pVirB5$_{R6Kdrd-wt}$ / pTrc99a-Tir-Cm ($St^R$, $Ap^R$, $Gm^R$, $Cm^R$) | Transformation LY4787 with pTrc99a-tir-Cm |
| LY4827 | DY330 / R388-Δ*kikA*::frt-c*at*-frt ($Kan^R$, $Cm^R$) | λRed frt-*cat*-frt (OL2929/OL2930) in place of R388 *kikA* on LY3125 |
| LY4842 | MS388 / R388-Δ*kikA*::frt-c*at*-frt ($St^R$, $Kan^R$, $Cm^R$) | LY4827 x MS388 to $St^R$, $Kan^R$, $Cm^R$ |
| LY4885 | MS388 / R388-Δ*kikA*::frt ($St^R$, $Kan^R$) | Derivative of LY4842, *cat* removed via pCP20 |
| LY4941 | MS388 / R388-Δ*kikA*::frt / pKikA$_{R388}$ ($St^R$, $Kan^R$, $Gm^R$) | Transformation LY4885 with pKikA$_{R388}$ |
| LY4978 | MS388 / R388-Δ*kikA*::frt / pTrc99a-Tir-Gm ($St^R$, $Kan^R$, $Gm^R$) | Transformation LY4885 with pTrc99a-Tir-Gm |
| LY4828 | DY330 / RP4-Δ*ap*::frt-Δ*trbM::*frt-*cat*-frt ($Kan^R$, $Tc^R$, $Cm^R$) | λRed frt-*cat*-frt (OL2931/OL2932) in place of RP4 *trbM* on LY4699 |
| LY4843 | MS388 / RP4-Δ*ap*::frt-Δ*trbM*::frt-*cat*-frt ($St^R$, $Kan^R$, $Tc^R$, $Cm^R$) | LY4828 x MS388 to $St^R$, $Kan^R$, $Cm^R$ |
| LY4886 | MS388 / RP4-Δ*ap*::frt-Δ*trbM*::frt ($St^R$, $Kan^R$, $Tc^R$) | Derivative of LY4843, *cat* removed via pCP20 |
| LY4943 | MS388 / RP4-Δ*ap*::frt-Δ*trbM*::frt / pTrbM$_{RP4}$ ($St^R$, $Kan^R$, $Tc^R$, $Gm^R$) | Transformation LY4886 with pTrbM$_{RP4}$ |
| LY4980 | MS388 / RP4-Δ*ap*::frt-Δ*trbM*::frt / pTrc99a-Tir-Gm ($St^R$, $Kan^R$, $Tc^R$, $Gm^R$) | Transformation LY4886 with pTrc99a-Tir-Gm |
| LY4940 | MS388 / RP4-Δ*ap*::frt / pTrc99a-Tir-Gm ($St^R$, $Kan^R$, $Tc^R$, $Gm^R$) | Transformation LY4686 with pTrc99a-Tir-Gm |
| LY4831 | MS388 / RP4-Δ*Ap*::frt-Δ*trbJ*$_{B5}$::frt / pTrbJ$_{B5-}$ΔGIP ($St^R$, $Kan^R$, $Tc^R$, $Gm^R$) | Transformation LY4779 with pTrbJ$_{B5-}$ΔGIP |
| LY4829 | MS388 / R388-Δ*trwJ*$_{B5}$*::*frt / pTrwJ$_{B5-}$ΔGIP ($St^R$, $Kan^R$, $Gm^R$) | Transformation LY4654 with pTrwJ$_{B5-}$ΔGIP |
| LY5236 | MS388 / R388-Δ*trwJ*$_{B5}$::frt / p$_{VSV-G}$TrwJ$_{B5- Strep}$ / pTrc99a-Cm ($St^R$, $Kan^R$, $Gm^R$, $Cm^R$) | Transformation LY4654 with p$_{VSV-G}$TrwJ$_{B5-Strep}$ and pTrc99a-Cm |
| LY5237 | MS388 / R388-Δ*trwJ*$_{B5}$::frt / p$_{VSV-G}$TrwJ$_{B5- Strep}$ / pTrc99a-Tir-Cm ($St^R$, $Kan^R$, $Gm^R$, $Cm^R$) | Transformation LY4654 with / p$_{VSV-G}$TrwJ$_{B5-Strep}$ and pTrc99a-Tir-Cm |
| LY5320 | MS388 / R388-Δ*trwJ*$_{B5}$::frt / pTrwJ$_{B5-Strep}$ / pTrc99a-Cm ($St^R$, $Kan^R$, $Gm^R$, $Cm^R$) | Transformation LY4654 with pTrwJ$_{B5-Strep}$ |
| LY5321 | MS388 / R388-Δ*trwJ*$_{B5}$::frt / pTrwJ$_{B5-Strep}$ / pTrc99a-Tir-Cm ($St^R$, $Kan^R$, $Gm^R$, $Cm^R$) | Transformation LY4654 with pTrwJ$_{B5-Strep}$ |

Abbreviation *cat* and *kan* refers to insertion conferring resistance to chloramphenicol and kanamycin.
$St^R$, $Tc^R$ $Ap^R$, $Cm^R$, $Kan^R$ and $Erm^R$ refer to streptomycin, tetracycline, ampicillin, chloramphenicol, kanamycin and erythromycin resistances, respectively. *frt* refers to the FLP site-specific recombination site.

### Table S4: plasmid list.

| Name | Construct and usage | Source or reference |
|---|---|---|
| pKO3-Kn (pBG53) | Gene replacement vector, *sacB*, $Cm^R$, ts | [4] |
| pSEVA351 | Carries the *cat* gene, $Cm^R$ | Gift from V. de Lorenzo (pSEVA collection) |

| | | |
|---|---|---|
| pCP20 | Flp expression plasmid, $Ap^R$, $Cm^R$, ts | [6] |
| pR6K-frt-*cat*-frt-$P_{tac}$-mCherry (pDJ6) | Template for *ap* to *frt-cat-frt* substitution on LY1701, $Cm^R$ | [7] |
| pR6K-sfGFP-frt-*cat*-frt | Template of *frt-cat-frt* for *virB5* (LY4574, LY4764), *kikA* (LY4827) and *trbM* (LY4828) deletions, $Cm^R$ | [7] |
| pROD83 | Carries the *ypet* gene, $Kn^R$ | Gift from R. Reyes-Lamothe |
| pKD3 | Template plasmid for *frt*-flanked *cat* cassette, $Cm^R$, $Ap^R$, $Cm^R$ | [6] |
| pSEVA351 | Carries the *cat* gene, $Cm^R$ | Gift from V. de Lorenzo (pSEVA collection) |
| pSEVA651 | Carries the *acc3* gene, $Cm^R$ | Gift from V. de Lorenzo (pSEVA collection) |
| pKO3-Kn-ΔTn1999 (pBG54) | Template plasmid for Tn*1999* deletion, $Kan^R$, ts | 500 bp homologies upstream and downstream of Tn*1999.* (OL757/OL758; OL836/OL837; OL838;OL839) |
| pTrc99a | Carries the *lacI* gene, $Ap^R$ | GE healthcare |
| pTrc99a-Gm (pBG57) | Expression vector, $Gm^R$ | Replacement of *ap* with *aac3* gene from pSEVA651 by GA cloning (OL679/OL68; OL897/OL898) |
| pTrc99a-Gm-Tir (pBG58) | *tir* gene expressed from the pTrc promoter, $Gm^R$ | Amplification *tir* gene from pBG54 and cloning into pBG57 by GA cloning. (OL602/OL603; OL899/OL900) |
| pTrc99a-$Tir_{E135A/E136A}$ (pBG75) | $tir_{E135A/E136A}$ mutant under the pTrc promoter, $Gm^R$ | Deletion of Ypet from pTrc99a-Ypet-TirE135A/E136A by GA cloning. (OL899/OL1060; OL1059/OL603) |
| pTrc99a-$Tir_{H170A}$ (pLC4) | $tir_{H170A}$ mutant expressed from the pTrc promoter, $Gm^R$ | pTrc99a-Tir-Gm mutagenesis by IVA cloning. (OL1061/OL1062) |
| pTrc99a-Ypet-Tir (pBG61) | *tir* gene N-terminaly fused to *ypet* gene expressed from the pTrc promoter, $Gm^R$ | Insertion of Ypet from pROD83 on pTrc99a-Tir-Gm by GA cloning. (OL925/OL603; OL926/OL927) |
| pTrc99a-Ypet-$Tir_{E135A/E136A}$ (pLC1) | $tir_{E135A/E136A}$ N-terminal fusion to *ypet* gene expressed from the pTrc promoter, $Gm^R$ | pTrc99a-Ypet-Tir mutagenesis by IVA cloning. (OL1059/OL1060) |
| pTrc99a-Ypet-$Tir_{H170A}$ (pLC3) | $tir_{H170A}$ mutant N-terminal fusion to *ypet* gene expressed from the pTrc promoter, $Gm^R$ | pTrc99a-Ypet-Tir mutagenesis by IVA cloning. (OL1059/OL1060) |
| pTrc99a-Cm | Expression vector, $Cm^R$ | Replacement of GmR of pTrc99a-Gm by CmR from pKD3. (OL1836/OL2546; OL1837/OL2547) |
| pTrc99a-Tir-Cm | *tir* gene from restored pOXA-48 under the pTrc promoter, $Cm^R$ | Replacement of GmR of pTrc99a-Tir-Gm by CmR from pSEVA351. (OL2499/OL2500; OL2665/OL2666) |
| pSC101-Ppa | Expression vector used for complementation experiments, $Gm^R$ | [3] |
| $pTrwJ_{B5-wt}$ | $trwJ_{B5}$ gene of R388 carrying the GIPV expressed from the *PA1/04/03* promoter of pSC101-Ppa, $Gm^R$ | Insertion of $trwJ_{B5}$ from R388 in pSC101-Ppa. (OL2676/OL2677; OL2674/OL2675) |
| $pTrwJ_{B5-GVPV}$ | $trwJ_{B5}$ gene of R388 carrying the GVPV mutant motif expressed from the *PA1/04/03* promoter of pSC101-Ppa, $Gm^R$ | Mutagenesis from GIPV to GVPV on $pTrwJ_{B5-wt}$ by IVA cloning. (OL2827/OL2826) |
| $pTrwJ_{B5-GIIV}$ | $trwJ_{B5}$ gene of R388 carrying the GIIV mutant motif expressed from the *PA1/04/03* promoter of pSC101-Ppa, $Gm^R$ | Mutagenesis from GIPV to GIIV on $pTrwJ_{B5-wt}$ by IVA cloning. (OL2678/OL2679) |
| $pTrwJ_{B5-GVIV}$ | $trwJ_{B5}$ gene of R388 carrying the GVIV mutant motif expressed from the *PA1/04/03* promoter of pSC101-Ppa, $Gm^R$ | Mutagenesis from GIPV to GVIV on $pTrwJ_{B5-wt}$ by IVA cloning. (OL2924/OL3030) |

| | | |
|---|---|---|
| $pTrbJ_{B5\text{-}wt}$ | $trbJ_{B5}$ gene of RP4 carrying the GIPV wild type motif expressed from the *PA1/04/03* promoter of pSC101-Ppa, $Gm^R$ | Insertion of $trbJ_{B5}$ from RP4 in pSC101-Ppa. (OL2802/OL2803; OL2800/OL2801) |
| $pTrbJ_{B5\text{-}GVPV}$ | $trbJ_{B5}$ gene of RP4 carrying the GVPV mutant motif expressed from the *PA1/04/03* promoter of pSC101-Ppa, $Gm^R$ | Mutagenesis from GIPV to GVPV on $pTrbJ_{B5\text{-}wt}$ by IVA cloning. (OL2928/OL3031) |
| $pTrbJ_{B5\text{-}GIIV}$ | $trbJ_{B5}$ gene of RP4 carrying the GIIV mutant motif expressed from the *PA1/04/03* promote rof pSC101-Ppa, $Gm^R$ | Mutagenesis from GIPV to GIIV on $pTrbJ_{B5\text{-}wt}$ by IVA cloning. (OL2927/OL2928) |
| $pTrbJ_{B5\text{-}GVIV}$ | $trbJ_{B5}$ gene of RP4 carrying the GVIV mutant motif expressed from the *PA1/04/03* promoter of pSC101-Ppa, $Gm^R$ | Mutagenesis from GIPV to GVIV on $pTrbJ_{B5\text{-}wt}$ by IVA cloning. (OL2928/OL3033) |
| $pVirB5_{R6Kdrd\text{-}GIPV}$ | *virB5* gene of R6Kdrd carrying the GIPV mutant motif expressed from the *PA1/04/03* promoter of pSC101-Ppa, $Gm^R$ | Mutagenesis from GVIV to GIPV on $pVirB5_{R6Kdrd\text{-}wt}$ by IVA cloning. (OL2990/OL2989) |
| $pVirB5_{R6Kdrd\text{-}GVPV}$ | *virB5* gene of R6Kdrd carrying the GVPV mutant motif expressed from the *PA1/04/03* promoter of pSC101-Ppa, $Gm^R$ | Mutagenesis from GVIV to GVPV on $pVirB5_{R6Kdrd\text{-}wt}$ by IVA cloning. (OL2820/OL2821) |
| $pVirB5_{R6Kdrd\text{-}GIIV}$ | *virB5* gene of R6Kdrd carrying the GIIV mutant motif expressed from the *PA1/04/03* promoter of pSC101-Ppa, $Gm^R$ | Mutagenesis from GVIV to GIIV on $pVirB5_{R6Kdrd\text{-}wt}$ by IVA cloning. (OL2990/OL3034) |
| $pVirB5_{R6Kdrd\text{-}wt}$ | *virB5* gene of R6Kdrd carrying the wt GVIV motif, expressed from the *PA1/04/03* promoter on pSC101-Ppa, $Gm^R$ | Insertion of *virB5* from R6Kdrd in pSC101-Ppa. (OL2818/OL2819; OL2816/OL2817) |
| pKikA | *kikA* gene of R388 expressed from the *PA1/04/03* promoter on pSC101-Ppa, $Gm^R$ | Insertion of *kikA* from R388 in pSC101-Ppa. (OL2933/OL2934; OL2935/OL2936) |
| pTrbM | *trbM* gene of RP4 expressed from the *PA1/04/03* promoter on pSC101-Ppa, $Gm^R$ | Insertion of *trbM* from RP4 in pSC101-Ppa. (OL2937/OL2938; OL2939/OL2940) |
| $pTrwJ_{B5}\Delta GIP$ | $trwJ_{B5}$ gene of R388 carrying the ΔGIP mutation, expressed from the PA1/04/03 promoter on pSC101-Ppa, $Gm^R$ | Deletion of GIP from GIPV on $pTrwJ_{B5\text{-}wt}$ by IVA cloning. (OL2923/OL2924) |
| $pTrbJ_{B5\text{-}}\Delta GIP$ | $trbJ_{B5}$ gene of RP4 carrying the ΔGIP mutation, expressed from the *PA1/04/03* promoter on pSC101-Ppa, $Gm^R$ | Deletion of GIP from GIPV on $pTrbJ_{B5\text{-}wt}$ by IVA cloning. (OL2925/OL2926) |
| $p_{VSV\text{-}G}TrwJ_{B5\text{-}Strep}$ | $trwJ_{B5}$ gene of R388 fused to an N-terminal VSV-G tag and a C-terminal Strep tag, expressed from the *PA1/04/03* promoter on pSC101-Ppa, $Gm^R$ | Insertion of VSV-G and Strep tag on $pTrwJ_{B5\text{-}wt}$ by GA cloning. (OL3148/OL3149; OL3150/OL3147) |
| $pTrwJ_{B5\text{-}Strep}$ | $trwJ_{B5}$ gene of R388 fused to a C-terminal Strep tag, expressed from the *PA1/04/03* promoter on pSC101-Ppa, $Gm^R$ | Insertion of Strep tag on $pTrwJ_{B5\text{-}wt}$ by GA cloning. (OL3149/OL3150) |

### Table S5: primer list.

| Primer | Sequence |
|---|---|

| | |
| --- | --- |
| OL37 | GCTCCAGCCTACACCCGGGTTATTTGTAGAGCTCATCCAT |
| OL38 | CCCGGGTGTAGGCTGGAG |
| OL55 | AGGGTGGTGAATATGTCTAAAGGTGAAGAACTGTTCACCG |
| OL181 | GTGTAGGCTGGAGCTGCTTC |
| OL339 | CCGTTTGAGCAGTCATGT |
| OL361 | TCCTCCTTAGTTCCTATTCC |
| OL371 | ATTCACCACCCTGAATTGACTCT |
| OL387 | TTTTGTGGAGCGCGCGGACCGCGGTCCAA |
| OL602 | GATCCTCTAGAGTCGACCTGCAGGC |
| OL603 | CATGGTCTGTTTCCTGTGTGAAATT |
| OL679 | CAGGGGTCCCCAATAATTACGATTT |
| OL680 | GGCTGACGCCGTTGGATACACCAAG |
| OL713 | GAAAGCGGGCAGTGACGTTGACACCCAAGGGAAAATTTATCAAAA |
| OL757 | CGGATTATCCCGTGACAGGT |
| OL758 | AAGTGGTCAGACTGGAAAAT |
| OL824 | TGTCGGTGAACGCTCTCTGGACCGCGGTCCTGTATCCAACGGCGTCAGCC |
| OL832 | CATTAGACGTATAATGTTTTTACTGATTCAAATCAGTACCATTGTGTAGGCTGGAGCTGC |
| OL833 | TCAGAAGAGGTCATAATGCACCTGTAAGGCTGTTTAGGAATCTGCTATGTGGTGCTATCT |
| OL834 | AAATCGTAATTATTGGGGACCCCTGCGTCTCATTTTCGCCAAAAG |
| OL835 | ACCGCGGTCCGCGCGCTCCACAAAAGGCAGTTATTGGTGCCCTTA |
| OL836 | CTCTGATTTTCCAGTCTGACCACTTATTTCACTTTCTCCATTAAA |
| OL837 | CTCGAACGGAAGACGTTCAGCATGACACCACGG |
| OL838 | GTCATGCTGAACGTCTTCCGTTCGA |
| OL839 | GAATGACCTGTCACGGGATAATCCGCAGCCGCCGGCGCATCCAGC |
| OL845 | AAATCAATCTAAAGTATATATGAGTAAACTTGGTCTGACATCCTCCTTAGTTCCTATTCC |
| OL846 | ATGGTTTCTTAGACGTCAGGTGGCACTTTTCGGGGAAATGGTGTAGGCTGGAGCTGCTTC |
| OL897 | AAATCGTAATTATTGGGGACCCCTGCTTCTGCTTAATTTGATGCC |
| OL898 | CTTGGTGTATCCAACGGCGTCAGCCCTGTCAGACCAAGTTTACTC |
| OL899 | AACAATTTCACACAGGAAACAGACCATGATTCAGTCACGTAATAA |
| OL900 | GCCTGCAGGTCGACTCTAGAGGATCTCAGCCCAACAGTAAACCCA |
| OL925 | ATTCAGTCACGTAATAAATA |
| OL926 | AATTTCACACAGGAAACAGACCATGTCTAAAGGTGAAGAATT |
| OL927 | GCAGATATTTATTACGTGACTGAATCGCGCTGCCAGAACCAGCGG |
| OL1059 | CCCGCTGAATGCGGCAATCCTGTTCCGTGGTGTCAT |
| OL1060 | GGAACAGGATTGCCGCATTCAGCGGGGCAAGGATAA |
| OL1061 | TTGCCGCCGTGGCTATGCAGTATCAGAACCTGCT |
| OL1062 | TGATACTGCATAGCCACGGCGGCAAACAGCAAAG |
| OL1306 | ATGCAAGCTCTAGAGGCATC |
| OL1691 | CTTGGTGTATCCAACGGCGTCAGCCAATTCGCGCGCGAAGGCGAA |
| OL1692 | GGTGTCAACGTCACTGCCCGCTTTCTCAGAATATTTGCCAGAACC |
| OL1693 | TATTTGATGCCTCTAGAGCTTGCATGCTTAATTTCTCCTCTTTAA |
| OL1836 | AAGAGTTTGTAGAAACGCAAAAAGGCC |
| OL1837 | GGCCTTTTTGCGTTTCTACAAACTCTTTGATCGGCACGTAAGAGGTT |
| OL2499 | TGCATGCCTGCAGGTCGACTCTAGATTATTTGCAGCGCTGAAGCAGTT |
| OL2500 | TTTTTGGGCTAGCGAATTCGAGCTCAGGGGAATTCACCATGGCTATTCAATCCCTTCAGTTCCGTAAC |
| OL2546 | CTGTCAGACCAAGTTTACTC |
| OL2547 | GAGTAAACTTGGTCTGACAGTCATCGCAGTACTGTTGTAT |
| OL2665 | TTTTTGGGCTAGCGAATTCGAGCTCAGGGGAATTCACCATGTGGAAACGTGGCGAAAACAAAG |
| OL2666 | TGCATGCCTGCAGGTCGACTCTAGATTACTGCGGGTAATCATTCATATCCGG |
| OL2671 | CTTCCTAGACCGTGTGAAAGCCGAAAGGAGCGACGTATGAAATCCTCCTTAGTTCCTATTC |
| OL2672 | CAGAGCCGACACCATCAACAGGGGTACGAGTATCTTTTTCATGTGTAGGCTGGAGCTGCTTC |
| OL2674 | ATGAAGAAGCTGGTTATGACGGCG |
| OL2675 | TCATTGGATAGTCGGCATTCCTTG |
| OL2676 | CCAAGGAATGCCGACTATCCAATGACAAGCTCTAGAGGCATCAAA |
| OL2677 | CGCCGTCATAACCAGCTTCTTCATCATGCTTAATTTCTCCTCTT |
| OL2678 | CCCAGGGTATTATTGTTTTCGACGGCACGCGGGC |
| OL2679 | CCGTCGAAAACAATAATACCCTGGGCCATTACAG |
| OL2794 | CATGACGTTTTCTAAGCCCTACCAGGCGTTTGACTATTAAAATCCTCCTTAGTTCCTATTC |

| | |
|---|---|
| OL2795 | AGTTGGATTTCTTCATCGCGCCTCCCCTCACCAGGTCTTAGTGTAGGCTGGAGCTGCTTC |
| OL2800 | GCCCGTCTAAGACCTGGTGACAAGCTCTAGAGGCATCAAA |
| OL2801 | GGCTAAAACATTCTTAGCGAGCTTCTTCATGCTTAATTTCTCCTCTT |
| OL2802 | AAGAGGAGAAATTAAGCATGAAGAAGCTCGCTAAGAATGTTTTAGCC |
| OL2803 | TTTGATGCCTCTAGAGCTTGTCACCAGGTCTTAGACGGGC |
| OL2812 | GATACATATCTTGAACGGGCTAACCGTGGAGTCAAATAAGGTGTAGGCTGGAGCTGCTTC |
| OL2813 | GAATTAAATTTAGCTTTCTCATCATGACTCCTTAGTTAAGTTATCCTCCTTAGTTCCTATTC |
| OL2816 | CGAAGCAGAGTTTTGAACTTAACTAACAAGCTCTAGAGGCATCAAA |
| OL2817 | CAGCTTAATGCTAAAGCGAGGTATAGTTTTTTCATGCTTAATTTCTCCTCTT |
| OL2818 | AAGAGGAGAAATTAAGCATGAAAAAACTATACCTCGCTTTAGCATTAAGCTG |
| OL2819 | TTTGATGCCTCTAGAGCTTGTTAGTTAAGTTCAAAACTCTGCTTCG |
| OL2820 | CTTTAGCTCTTACTGAGGGCGTACCGGTCCATGATGCC |
| OL2821 | GCTGATTTGGCATCATGGACCGGTACGCCCTCAG |
| OL2827 | GCTGATTTGGCATCATGGACCGGTACGCCCTCAG |
| OL2826 | TGGCCCAGGGTGTTCCTGTTTTCGACGGCACGC |
| OL2828 | GAAAACAGGAACACCCTGGGCCATTACAGGGC |
| OL2829 | GCCCAGGGTATTGTTGTTTTCGACGGCACGC |
| OL2923 | CAAGCCCTGTAATGGCCCAGGTTTTCGACGGCACGCGGGC |
| OL2924 | CTGGGCCATTACAGGGCTTG |
| OL2925 | CACGCCTGCGCAAGCGGTCATCGACGGCACCAACCTG |
| OL2926 | CGCTTGCGCAGGCGTGACCG |
| OL2927 | GCGCAAGCGGGCATTATTGTCATCGACGGCACCAACCTG |
| OL2928 | AATGCCCGCTTGCGCAGGCGTG |
| OL2929 | GCAATTTTGACAACTATCTCACTCCCAAGGAGGTTACACCAATCCTCCTTAGTTCCTATTC |
| OL2930 | GCACATGGCAGCGATCACCGCGAACTCTGCCAGTGCCATAGTGTAGGCTGGAGCTGCTTC |
| OL2931 | AGCCCGCCCAATCCTGAAACGACTCTTAGGAGCTACGACCAATCCTCCTTAGTTCCTATTC |
| OL2932 | GTGCCAGCAGCTTGGCAAACGGCATCGCTATCCCCTCCCCGTGTAGGCTGGAGCTGCTTC |
| OL2933 | CATCATCGGGTGCGGTACTGACAAGCTCTAGAGGCATCAAA |
| OL2934 | GAAACGACGGTCATTTTTCGGTTCATGCTTAATTTCTCCTCTT |
| OL2935 | AAGAGGAGAAATTAAGCATGAACCGAAAAATGACCGTCGTTTC |
| OL2936 | CGTTTTATTTGATGCCTCTAGAGCTTGTCAGTACCGCACCCGATGATG |
| OL2937 | CCTACCGTCGGTTCGAGCGGTAACAAGCTCTAGAGGCATCAAA |
| OL2938 | CGACGAGAACGCTTTTTTCAGTTGCATGCTTAATTTCTCCTCTT |
| OL2939 | AAGAGGAGAAATTAAGCATGCAACTGAAAAAAGCGTTCTCGTCG |
| OL2940 | CGTTTTATTTGATGCCTCTAGAGCTTGTTACCGCTCGAACCGACGGTAG |
| OL2990 | GCCCTCAGTAAGAGCTAAAGCGTTTAC |
| OL2989 | GCTCTTACTGAGGGCATTCCGGTCCATGATGCCAAATCAGCAATAG |
| OL3030 | CAAGCCCTGTAATGGCCCAGGGTGTTATTGTTTTCGACGGCACGCGGGC |
| OL3031 | GCGCAAGCGGGCGTTCCGGTCATCGACGGCACCAACCTG |
| OL3032 | GCGCAAGCGGGCATTGTGGTCATCGACGGCACCAACCTG |
| OL3033 | GCGCAAGCGGGCGTTATCGTCATCGACGGCACCAACCTG |
| OL3034 | GCTCTTACTGAGGGCATAATCGTCCATGATGCCAAATCAGCAATAG |
| OL3035 | GCTCTTACTGAGGGCATAGTCGTCCATGATGCCAAATCAGCAATAG |
| OL3147 | TTTTCCTAATCTATTCATTTCAATATCTGTATACTGGGCCATTACAGGGCTTGC |
| OL3148 | GCCCAGTATACAGATATTGAAATGAATAGATTAGGAAAAGGTATTCCTGTTTTCGACGGCACG |
| OL3149 | TTTTTCGAACTGCGGGTGGCTCCATTGGATAGTCGGCATTCCTTGG |
| OL3150 | TGGAGCCACCCGCAGTTCGAAAAATGACAAGCTCTAGAGGCATC |
